# Harnessing MYC and cyclin T1 to promote astroglia proliferation and regenerative potential

**DOI:** 10.64898/2026.12.10.772897

**Authors:** Giada Vanacore, Marzieh Moradi, Ibrahim Genel, Christopher A.P. Batho, Adam Seaton, Jens Bager Christensen, Catherine H. Wilson, N. Sumru Bayin

## Abstract

The mammalian brain has limited regeneration, and the underlying mechanisms are poorly understood. The neonatal mouse cerebellum can regenerate neurons after injury at birth via adaptive reprogramming of gliogenic *nestin*-expressing progenitors (NEPs). However, the cerebellum’s regenerative potential declines with age. We identify MYC and cyclin T1 as key regulators of NEP proliferation and potential targets for overcoming the age-dependent limitations in brain regeneration. Importantly, we show that *Myc* and *Ccnt1* synthetic modified (mod) RNA selectively induce transient proliferation in cerebellar astroglia. However, proinflammatory signaling upon injury impairs these effects. Our results highlight modRNAs as a promising gene delivery tool in the brain and the proliferative roles of MYC and cyclin T1 in injury-responsive glial cells, with potential implications for future regenerative therapies.

## INTRODUCTION

Acquired brain injuries, such as traumatic brain injury and stroke, are major causes of disability and morbidity worldwide(*1*). Unfortunately, the mammalian brain has limited capacity to regenerate after injury(*2*). Injuries to brain regions with complex cytoarchitecture and distributed neural circuitry, like the cerebellum, are particularly challenging to develop regenerative approaches, as transplantation may be inefficient. Therefore, there is a desperate need for therapies that stimulate neuronal regeneration via activation of endogenous mechanisms.

The cerebellum is a folded hindbrain structure critical for motor coordination and higher-level emotional and cognitive functions(*3*). Unlike the rest of the brain, the cerebellum continues to develop postnatally, with neurogenesis proceeding up to two weeks after birth in mice (6 months in humans)(*4, 5*). During this developmental period, the rhombic-lip-derived granule cell progenitors (GCPs) at the outermost layer of the cerebellum migrate inwards and give rise to the excitatory neurons (granule cells), while different molecular subtypes of the ventricular zone-derived *nestin-*expressing progenitors (NEPs) generate all the astroglia and later-born inhibitory neurons (Fig. 1A). Interestingly, the neonatal mouse cerebellum exhibits a remarkable regenerative capacity upon loss of different cell types at birth(*6–10*). However, this regenerative capacity is lost once postnatal neurogenesis ends, and the adult cerebellum fails to replace lost neurons after ischemic injury or granule cell ablation (Fig. 1A-D)(*11*). The striking age-dependent decline in the regenerative capacity of the mouse cerebellum makes it a powerful model for investigating drivers of neuron regeneration, providing a paradigm to study the poorly understood molecular and cellular mechanisms that could be stimulated to facilitate repair.

**Figure 1.**
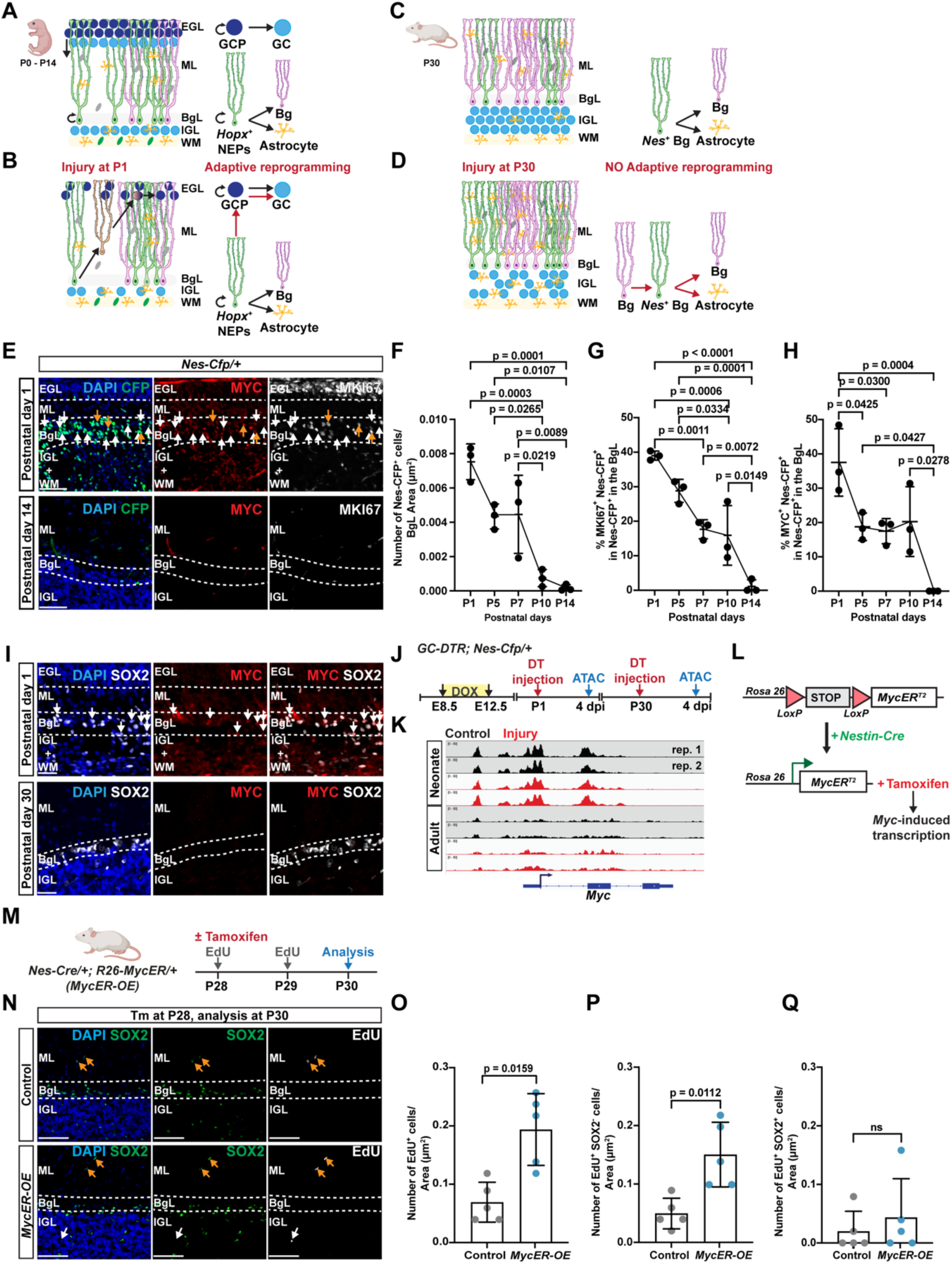
MYC expression is lost in the adult Bg, and its overexpression fails to induce Bg proliferation in the adult cerebellum. (A, B) Schematic of the neonatal mouse cerebellar cytoarchitecture, progenitor subtypes and their lineages during development (A) and upon injury at birth (B). (C, D) Schematic of the adult mouse cerebellar cytoarchitecture (C) and Bg/*Nes^+^* Bg responses upon ischemic injury to the adult cerebellum (C, D). (E) Immunofluorescent analysis of MYC, MKI67 and Nes-CFP+ on cerebellar sections from P1 and P14 *Nes-Cfp/+* mice. Orange arrows: MYC^+^ Nes-CFP^+^ MKI67^+^ cells; white arrows: MYC^+^ Nes-CFP^+^ MKI67^-^. (F) Quantification of the density of Nes-CFP^+^ cells in the BgL during cerebellum development (P1-P14) (One-way ANOVA, F_(4,10)_=19.34, p=0.0001, n=3). (G) Analysis of the percentage of MKI67^+^ Nes-CFP^+^ cells in the BgL (One-way ANOVA, F_(4,10)_=30.94, p<0.0001, n=3). (H) Analysis of the percentage of MYC^+^ Nes-CFP^+^ cells within the Nes-CFP^+^ cells in the BgL (One-way ANOVA, F_(4,10)_=11.58, p=0.0009, n=3). (I) Immunofluorescent analysis of P1 and P30 cerebella showing MYC expression in SOX2^+^ cells (NEPs and Bg) in the BgL. (J, K) Bulk ATAC-seq of FACS-isolated Nes-CFP^+^ cells from neonatal or adult control or injured cerebella 4 days after injury around *Myc* locus. (L, M) Schematic and experimental plan for inducible *Myc* overexpression (*MycER-OE*). (N) Immunofluorescent analysis of EdU^+^ cells in the P30 control and *MycER-OE* cerebella. Orange arrows indicate EdU^+^ SOX2^+^ cells; white arrows indicate EdU^+^ SOX2^-^ cells. (O) Quantification of EdU^+^ cell density (Mann-Whitney U-test, p=0.0159, n=5). (P, Q) Quantification reveals that the increase in EdU^+^ cell density in *MycER-OE* cerebella is associated with an increase in EdU^+^ SOX2^−^ cells (P), rather than EdU^+^ SOX2^+^ cells (Q) (P: Welch’s t-test, p=0.0112; Q: Mann-Whitney U-test, p=0.602; n=5). Multiple comparison tests are shown in the figure. mean±SD. Scale bars: 50 μm. ML: molecular layer, BgL: Bergmann glia layer, E/IGL: external/internal granule layer, WM: white matter.

Astroglia are central to the injury response in the brain and the regenerative responses in the developing cerebellum. Bergmann glia (Bg), a specialized cerebellar astrocyte, and their progenitors are the first to respond to injury in the neonatal cerebellum(*6, 7*). Upon loss of the GCPs at birth, a gliogenic subtype of the NEPs (gliogenic-NEPs), that resides in the Bg layer (BgL) and normally gives rise to the Bg and astrocytes, undergoes adaptive reprogramming and replenishes the lost cells (Fig. 1A, 1B)(*6, 7, 12*). During adaptive reprogramming, NEPs first proliferate and then switch from a gliogenic-to-neurogenic fate, marked by transient *Ascl1* expression, followed by migration to the site of injury and acquisition of a GCP identity (Fig. 1B). Although rare *nestin⁺* Bg (*Nes⁺* Bg) persist within the adult cerebellum, regenerative competence is lost (Fig. 1C)(*11*). Following focal cerebellar ischemia, *Nes⁺* Bg increase in number, likely through the acquisition of *Nes* expression by Bg, but fail to proliferate efficiently and regenerate neurons (Fig. 1D). Previously published bulk ATAC-seq data of NEPs and *Nes^+^* Bg from control and injured neonatal and adult mouse cerebella confirmed an age-dependent decrease in developmental and proliferative gene families, including cyclins and *Myc* proto-oncogenes(*11*). These suggest that the impaired regeneration in the adult cerebellum is partly driven by the silencing of proliferative mechanisms in the *Nes^+^* Bg, compared to their neonatal counterparts, NEPs. However, the mechanisms driving the age-dependent decline in the regenerative potential of NEPs and Bg remain unresolved.

The proto-oncogene *c-Myc* (hereafter referred to as *Myc)* is canonically associated with the induction of cell growth and proliferation. *Myc* regulates, either directly or indirectly, the expression of genes involved in many biological processes, including cell-cycle progression and metabolism to support rapidly dividing cells and facilitate cell-cycle re-entry in quiescent cells(*13–15*). Moreover, as a Yamanaka factor, *Myc* contributes to somatic cell reprogramming, highlighting its potential as a pro-regenerative factor(*16–18*). Whether reduced MYC activity in adult Bg contributes to the loss of cerebellar regenerative capacity remains unknown.

It is well established that deregulation of MYC activity can result in sustained proliferative signaling, uncontrolled cell growth, and ultimately tumorigenesis(*19*). Therefore, controlled and transient approaches are required to potentially manipulate MYC to stimulate regenerative responses. Modified mRNA (modRNA) technology has emerged as a safe and efficient gene delivery tool in therapeutic applications and a promising approach for regenerative medicine due to several beneficial features, particularly its ability to induce transient and rapid protein expression with minimal off-target effects(*20–22*). Whether modRNAs can be used for gene delivery to promote brain regeneration remains to be tested.

Here, we identified MYC and cyclin T1 (encoded by *Ccnt1)* as drivers of the age-dependent decline in NEP and Bg proliferation and characterized their expression throughout postnatal cerebellum development. Using an inducible gain-of-function mouse model, we showed that overexpression of *Myc* alone was insufficient to induce adult Bg proliferation in the absence of cyclin T1. We showed that co-expression of MYC and cyclin T1 correlates with increased NEP proliferation *in vivo* and *in vitro*. Chromatin accessibility profiling of cyclin T1^+^ and cyclin T1^-^ NEPs, together with pharmacological inhibition of positive transcription elongation factor b (P-TEFb), further supported a role of cyclin T1 and the P-TEFb complex in NEP proliferation. Finally, we tested whether combined overexpression of *Myc* and *Ccnt1* via modRNAs (*Myc+Ccnt1* modRNA) could promote proliferation of adult cerebellar astroglia to facilitate adaptive reprogramming. We found that *Myc+Ccnt1* modRNAs transiently increased the proliferation of primary NEPs and delayed glia differentiation *in vitro*. Using *ex vivo* and *in vivo* models, we demonstrated efficient modRNA delivery to cells of the adult mouse cerebellum, particularly Bg. We showed that *Myc+Ccnt1* modRNA selectively induced Bg proliferation *in vivo*. However, upon ischemic injury, *Myc+Ccnt1* modRNA-mediated Bg proliferation was impaired, potentially due to altered immune cell activity and heightened inflammatory responses. Collectively, our results provide insights into the molecular drivers of the age-dependent decline in cerebellum regeneration while establishing modRNAs as a gene-delivery method for potential therapies for the brain. Importantly, our results highlight the need for combinatorial approaches that target the inflammatory landscape of the injured brain to achieve functional repair and regeneration.

## RESULTS

### MYC expression and NEP proliferation decline as postnatal cerebellum development ends

To test whether reduction in *Myc* expression is associated with the age-dependent decline in the regenerative potential of the gliogenic-NEPs, we examined how the gliogenic-NEP density, their proliferative ability and MYC expression levels change during postnatal cerebellum development. Using cerebellar sections from *Nes-Cfp/+* reporter mice(*6, 23*) from postnatal day (P) 1, 5, 7, 10, and 14 (end of cerebellum neurogenesis) mice, we quantified the gliogenic-NEP density (Nes-CFP^+^) in the BgL (Fig. 1E) and found that density of Nes-CFP^+^ cells gradually declined as postnatal development progressed (Fig. 1F). Importantly, in addition to the reduced cell density, gliogenic-NEPs in the BgL also showed a consistent decline in their proliferative fraction between P1 and P14 (marked by MKI67 expression) (Fig. 1G). Together, these findings indicate that, as postnatal development ends, gliogenic-NEPs in the BgL decrease in number and progressively lose their proliferative ability. To determine whether changes in gliogenic-NEP proliferation are associated with changes in MYC expression, we performed immunofluorescent analysis for MYC and quantified the number of MYC^+^ cells within the gliogenic-NEPs in the BgL (Fig. 1E, 1H). We detected the highest proportion of MYC^+^ Nes-CFP^+^ cells at P1 (37.52±9.81%, n=3; Fig. 1H). At P5, the proportion of MYC^+^ Nes-CFP^+^ cells decreased 2.06±0.43-fold (n=3), compared to P1, but remained at similar levels until P10 (Fig. 1H). However, MYC expression in the gliogenic-NEPs in the BgL was ultimately lost at P14 (Fig. 1H). Analysis of MYC expression in SOX2^+^ astroglia in the BgL at P1 and P30 revealed high MYC expression in SOX2⁺ cells at P1, where the majority of the cells are gliogenic-NEPs, but the expression was lost in the Bg at P30 (Fig. 1I), further indicating that MYC expression is progressively lost during postnatal development as the gliogenic-NEPs differentiate into Bg. The temporal dynamics of MYC expression in the gliogenic-NEPs were further confirmed by the analysis of the previously published bulk ATAC-seq data from neonatal NEPs and adult *Nes^+^* Bg, where the Nes-CFP^+^ cells were FACS-isolated 4 days after injury from *Atoh1-Tta; TRE-Cre; R26^lox-STOP-loxDTR^; Nes-Cfp/+ (GC-DTR; Nes-Cfp/+)* control and injured neonatal and adult cerebella that were administered diphtheria toxin (DT) at P1 or at P30 (Fig. 1J)(*11*). Analysis of the *Myc* locus showed reduced chromatin accessibility in adult *Nes^+^* Bg, compared to the neonatal NEPs, in both control and injured cerebella (Fig. 1K). Collectively, these results indicate that, as cerebellar development progresses and gliogenic-NEPs differentiate into Bg, the reduced *Myc*-driven cellular proliferation could contribute to impaired regeneration in the adult cerebellum.

### *Myc* overexpression fails to promote astroglia proliferation in the adult cerebellum

To test whether overexpression of *Myc* in the adult mouse cerebellum could induce proliferation in Bg, we utilized a Cre-dependent overexpression allele which induces MycERT2 activity upon tamoxifen administration (*Rosa26^CAG-LSL-c-MycERT2^*)(*24*), in combination with *Nes-Cre*, which broadly labels cells in the nervous system starting at early embryonic development (Fig. 1L)(*25*). We administered tamoxifen to *Nes-Cre; R26 ^CAG-LSL-c-MycERT2^ (MycER-OE)* mice at P28 and analyzed proliferation via daily 5-Ethynyl-2-deoxyuridine (EdU) incorporation at P28 and P29, before collecting the brains at P30 (Fig. 1M, 1N). We observed a 2.8±0.89-fold (n=4) increase in the density of EdU^+^ cells in the cerebellum of *MycER-OE* mice compared to littermate controls that did not receive tamoxifen at P28 (Fig. 1O). However, the increased density of EdU^+^ cells was predominantly driven by SOX2^-^ cells (Fig. 1P) and was not significant within the SOX2^+^ astroglia (Fig. 1Q). Importantly, EdU^+^ cells were not observed in the BgL. Further characterization of the proliferative SOX2^-^ cells indicated that these consisted of vasculature and some microglia (Fig. S1A-B). In summary, these results suggest that *Myc* overexpression alone is not sufficient to induce Bg proliferation in the adult cerebellum, highlighting the involvement of additional cell-intrinsic and extrinsic factors.

### Expression of cyclin T1 rapidly declines in NEPs during development

Given that MYC upregulation alone was not sufficient to induce astroglia proliferation in the adult cerebellum, we next tested whether other mechanisms were involved. MYC has been shown to induce transcriptional elongation through its association with P-TEFb, a complex composed of cyclin T1 and cyclin-dependent kinase 9 (CDK9)(*15, 26–28*). Furthermore, we have reported that MYC requires cyclin T1 to elicit an efficient transcriptional response and cardiomyocyte proliferation in the adult heart, which, like the cerebellum, has poor regenerative potential after an injury(*24, 29, 30*). However, whether similar mechanisms apply to other non-regenerative tissues like the brain and whether manipulation of MYC and cyclin T1 activity in Bg could promote proliferation in the adult cerebellum remain to be studied. In particular, the expression levels of cyclin T1 during postnatal development and the function of cyclin T1 and P-TEFb in the cerebellum have not been characterized. Therefore, we first investigated whether cyclin T1 also exhibits a developmental expression pattern consistent with a potential role in NEP proliferation. Immunofluorescence analysis of *Nes-Cfp/+* cerebella and quantification of the number of cyclin T1^+^ cells within the gliogenic-NEPs (Nes-CFP^+^) in the BgL showed the highest proportion of cyclin T1^+^ in the Nes-CFP^+^ cells (26.95±2.32%, n=3) at P1 (Fig. 2A-B). However, by P7, the proportion of cyclin T1^+^ cells decreased by 2.34±0.19-fold (n=3), compared to P1, and the cyclin T1 expression in the Nes-CFP^+^ cells was ultimately lost by P14 (Fig. 2B), similar to the changes we observed with MYC expression levels (Fig. 1H). Moreover, cyclin T1 expression was high in the SOX2⁺ cells in the BgL at P1 but was lost in the Bg at P30 (Fig. 2C). These results indicate that cyclin T1 may also be associated with the proliferative NEPs during postnatal cerebellum development and may contribute to the age-dependent decline in the regenerative potential of the cerebellum. Interestingly, while Bg did not show detectable cyclin T1 expression at P30 by immunofluorescent analysis, cyclin T1 was highly expressed in the cerebellar neurons (Fig. S2A), showing that the reduction in cyclin T1 expression after postnatal development is particularly restricted to the SOX2⁺ progenitors/astroglia rather than a general decline in cyclin T1 expression throughout the cerebellum that MYC had shown.

**Figure 2.**
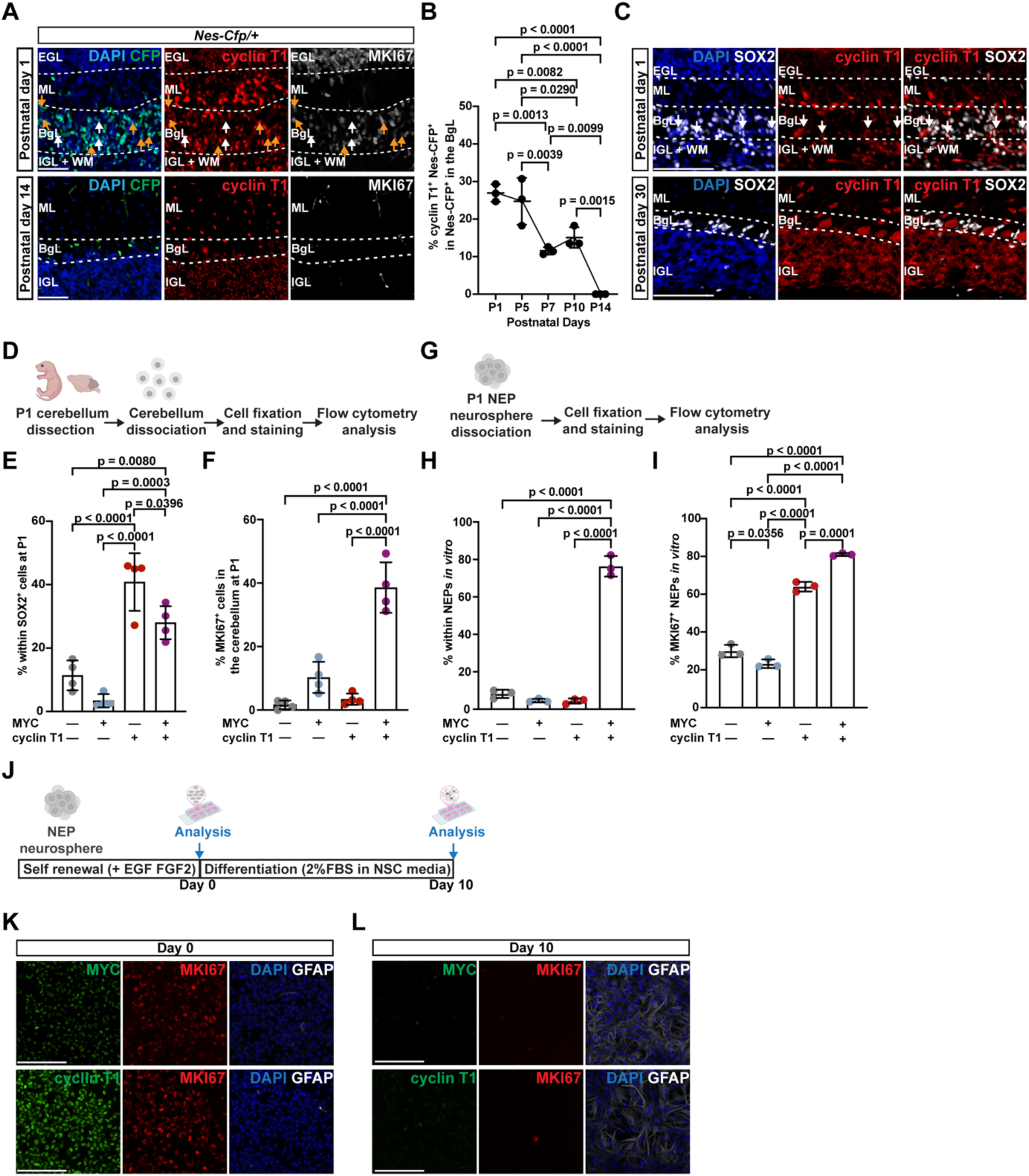
cyclin T1 expression is reduced as NEPs differentiate into Bg, and MYC and cyclin T1 co-expression correlates with NEP proliferation. **(A)** Immunofluorescent analysis of Nes-CFP and MKI67 on cerebellar sections from P1 and P14 *Nes-Cfp/+* mice. Orange arrows indicate cyclin T1^+^ Nes-CFP^+^ MKI67^+^ cells; white arrows indicate cyclin T1^+^ Nes-CFP^+^ MKI67^-^. **(B)** Analysis of the percentage of cyclin T1^+^ Nes-CFP^+^ cells in the Nes-CFP^+^ cells BgL (One-way ANOVA, F_(4,10)_=33.52, p<0.0001, n=3). **(C)** Immunofluorescent analysis of cyclin T1 in NEPs and Bg (SOX2^+^) at P1 and P30. **(D)** Experimental plan. **(E)** Intracellular flow cytometry analysis of MYC and cyclin T1 in SOX2^+^ cells from P1 cerebella (One-way ANOVA, F_(3,12)_=32.97, p<0.0001, n=4). Cells were gated based on SOX2 expression**. (F)** Analysis of the percentage of proliferating (MKI67^+^) MYC– and/or cyclin T1-expressing SOX2^+^ cells (One-way ANOVA, F_(3,12)_=50.91, p<0.0001, n=4). **(G)** Experimental plan **(H)** Intracellular flow cytometry analysis of MYC and cyclin T1 expression in primary NEP neurosphere cultures derived from P1 cerebellum (One-way ANOVA, F_(3,8)_=400.1, p<0.0001, n=3). **(I)** Analysis of the percentage of proliferating (MKI67^+^) MYC– and/or cyclin T1-expressing cells (One-way ANOVA, F_(3,12)_=397.3, p<0.0001, n=3). **(J)** Experimental plan. **(K, L)** Immunofluorescence analysis of MYC, cyclin T1, GFAP and MKI67 during *in vitro* differentiation of NEPs. Multiple comparison tests are shown in the figure. mean±SD. Scale bars: 50 μm. ML: molecular layer, BgL: Bergmann glia layer, E/IGL: external/internal granule layer, WM: white matter. EGF: Epidermal growth factor, FGF: fibroblast growth factor, FBS: fetal bovine serum

### MYC and cyclin T1 co-expression is associated with NEP proliferation

To determine whether *Ccnt1* expression marks a proliferative NEP state, we analysed previously published NEP scRNA-seq data(*31*). The analysis of the scRNA-seq of Nes-CFP^+^ cells isolated from P1, 2, 3 and 5 *Nes-Cfp/+* mice showed that NEPs in the S-phase of the cell cycle exhibited higher *Ccnt1* expression, according to the cell cycle scoring (Fig. S2B-G), suggesting that *Ccnt1* expression is associated with proliferating NEPs.

Because both MYC and cyclin T1 were expressed in a significant proportion of NEPs at P1 (Fig. 1H, Fig. 2B), we next asked whether their co-expression is associated with proliferative NEPs (MKI67^+^) during postnatal development. We performed intracellular staining for MYC, cyclin T1, and MKI67 in freshly dissociated P1 cerebella and analyzed their expression by flow cytometry (Fig. 2D) within the SOX2⁺ cell population, which represents NEPs and astroglia, including Bg (Fig. S2H-O). We found that, within the SOX2^+^ cells, 40.83±9.09% (n=4) were MYC^-^ cyclin T1^+^ and 28±5.23% (n=4) were MYC^+^ cyclin T1^+^ (Fig. 2E). Importantly, MYC⁺ cyclin T1⁺ cells exhibited the highest percentage of MKI67^+^ cells (38.58±7.95%, n=4) compared to the MYC^+^ or cyclin T1^+^ cells alone (Fig. 2F). Interestingly, within the MYC⁻ cyclin T1⁺, only 3.42±1.77% (n=4) of these cells were MKI67^+^ (Fig. 2F). Overall, these findings suggest that MYC and cyclin T1 co-expression is highly associated with proliferative NEPs in the postnatal developing cerebellum.

To further test the function of MYC and cyclin T1 in NEP proliferation, we established primary NEP neurosphere cultures that were isolated from P1 cerebella and cultured in suspension as neurospheres with 20 ng/mL EGF and FGF2 in a self-renewing state, where they recapitulate the molecular diversity of cerebellar NEPs(*31*). We investigated whether co-expression of cyclin T1 and MYC also correlated with proliferative potential in primary NEP neurosphere cultures by intracellular staining for MYC, cyclin T1 and MKI67 followed by flow cytometry (Fig. 2G, Fig. S2P-U). Consistent with the *in vivo* data (Fig. 2E-F), we found that, on average, 76.33±5.46% (n=3) of NEPs in culture co-expressed MYC and cyclin T1 (Fig. 2H), and this population also showed the highest percentage of MKI67^+^ cells (81±0.75%, n=3, Fig. 2I). Interestingly, MYC^-^ cyclin T1^+^ NEPs were 2.75±0.11-fold more proliferative (MKI67^+^) than MYC^+^ cyclin T1^-^ NEPs (Fig. 2I). Collectively, these findings strengthen the hypothesis that the combinatorial activity of MYC and cyclin T1 is required for NEP proliferation during postnatal cerebellar development.

Finally, we investigated whether *in vitro* NEP differentiation reduces MYC cyclin T1 expression, similar to the decline we observed *in vivo* as NEPs differentiate to Bg (Fig. 1H, Fig. 2B). Primary NEP neurosphere cultures can be cultured adherently and differentiated *in vitro* into neurons and glia via 2% serum treatment (Fig. 2J)(*31*). At day 0, before differentiation, nearly all cells expressed MYC, cyclin T1 and MKI67 (Fig. 2K). In contrast, after 10 days of *in vitro* differentiation, cyclin T1 levels dropped dramatically, and MYC and MKI67 expression was lost, while the cells began expressing the glial marker GFAP (Fig. 2L). In summary, these results show that the co-expression of MYC and cyclin T1 marks proliferating NEPs and that MYC and cyclin T1 expression is downregulated in NEPs during differentiation *in vivo* and *in vitro*.

### P-TEFb is required for NEP proliferation *in vitro*

Efficient transcriptional elongation by RNA polymerase II (POL II) is essential for cell proliferation because dividing cells must rapidly and continuously transcribe cell-cycle regulators and ribosome biogenesis genes to sustain growth. The transition of POL II from promoter-proximal pausing to productive elongation is coordinated via transcription factors alongside either the Super Elongation Complex (SEC) or BRD4, which recruit active P-TEFb(*32–34*). P-TEFb phosphorylates negative elongation factors (DSIF and NELF) as well as the serine 2 (Ser2) residue within the carboxy-terminal domain of POL II, releasing paused POL II and allowing elongation and subsequent transcription (Fig. 3A). Despite the central role of the P-TEFb complex in transcriptional regulation, cyclin T1’s functional association with a proliferative NEP state remains unknown.

To test whether cyclin T1^+^ NEPs showed enrichment for molecular mechanisms that promote proliferation, we assessed the differentially accessible regions in cyclin T1^+^ cells compared to the cyclin T1^-^ cells using primary NEP neurosphere cultures, as they faithfully represent MYC and cyclin T1 expression dynamics and their correlation with the proliferative state. We performed CaTS-ATAC on cyclin T1^+^ and cyclin T1^-^ primary NEPs that were fixed, intracellularly stained for cyclin T1, and then FACS-isolated for bulk ATAC sequencing, as previously described (n=3, Fig. 3B, Fig. S3A-S3B)(*35*). We found that open regions in the cyclin T1^-^ NEPs are primarily enriched at distal intergenic regions (Fig. S3C), while in the cyclin T1^+^ NEPs they are enriched at the promoters (Fig. S3D). Principal component analysis (PCA) showed that cyclin T1^+^ and cyclin T1^-^ showed differences in their chromatin accessibility (Fig. 3C). We identified and compared the significantly accessible chromatin regions between cyclin T1^+^ and cyclin T1^-^ cells. Hierarchical clustering of the differentially open chromatin regions (|log2fc|>0.5; FDR<0.1) in cyclin T1^+^ (n=578 genes, Supplementary Table 1) and cyclin T1^-^ cells (n=577 genes, Supplementary Table 1) also showed that samples clustered according to cyclin T1 expression (Fig. 3D), confirming the PCA analysis that cyclin T1 expression is associated with distinct chromatin accessibility profiles in NEPs. Gene Ontology (GO) analysis of genes associated with differentially open chromatin in the cyclin T1^+^ NEPs compared to the cyclin T1^-^ cells revealed GO terms related to cell proliferation and nervous system development (Fig. 3E, Supplementary Table 2), supporting our observations that cyclin T1 marks a chromatin accessibility profile associated with a proliferative progenitor state. Interestingly, additional GO terms related to epigenetic regulation of gene expression and stem cell differentiation were also observed in these cells, highlighting a role for cyclin T1 in development beyond the cell cycle.

To further investigate the role of cyclin T1 in NEPs and determine whether P-TEFb activity is required to promote NEP proliferation, we pharmacologically inhibited the P-TEFb complex *in vitro* and assessed both NEP proliferation and MYC expression. We utilized LDC000067, a commercially available selective CDK9 inhibitor (Fig. 3F)(*36*). We established adherent primary NEP cultures, treated them with DMSO or 1 μM CDK9i for 6 hours (in line with previously reported experimental paradigms (Fig. 3G)(*36*) and performed immunofluorescence staining (Fig. 3H-I). As expected, we observed reduced fluorescence intensity of phosphorylated Ser2 POL II in primary NEPs treated with CDK9i compared to the DMSO-treated cells (Fig. 3L), confirming P-TEFb inhibition and reduced transcriptional elongation by Pol II. Furthermore, quantification of MYC expression revealed a 2.07±0.10-fold (n=3) decrease in the percentage of primary NEPs expressing MYC upon CDK9i treatment, compared to the DMSO controls (Fig. 3M). Finally, CDK9i treatment induced approximately a 3.04±0.77-fold (n=3) decline in the mitotic marker phosphohistone H3 (PH3), compared to the DMSO controls in primary NEP cultures (Fig. 3J-K, 3N). In summary, these findings indicate that cyclin T1, via the P-TEFb complex, is required for NEP proliferation. Together with the observed downregulation of MYC and cyclin T1 in NEPs as postnatal cerebellar development ends and NEPs differentiate, we propose a mechanism in which MYC cooperates with cyclin T1 to promote NEP proliferation, and the absence of this mechanism impairs Bg proliferation upon injury to the adult cerebellum.

### *Myc* overexpression increases gliogenic-NEP/Bg proliferation in a cyclin T1-dependent manner *in vivo*

Given that cyclin T1 is implicated in NEP proliferation and previous literature suggests that *Myc* promotes proliferation in a cyclin T1-dependent manner in cardiomyocytes(*24*), we wanted to test whether co-expression of MYC and cyclin T1 could promote gliogenic-NEP and Bg proliferation *in vivo,* using *MycER-OE* mice. We administered tamoxifen at P7 and P10 (Fig. 3O, Fig. S4A) because endogenous cyclin T1 remains partially expressed at these ages (Fig. 1H, Fig. 2B), but gliogenic NEP density and proliferation decline (Fig. 1F-G). Animals received two doses of EdU (at the time of tamoxifen induction and 24 h after), and the brains were collected 2 days after tamoxifen injection (Fig. 3P, Fig. S4B). At P9, we observed a 1.93±0.34-fold (n=4) increase in the density of proliferating gliogenic-NEPs/Bg (SOX2^+^) in the BgL of *MycER-OE* mice compared to controls (Fig. 3Q). However, the density of proliferating SOX2^-^ cells remained unchanged between control and *MycER-OE* mice (Fig. 3R). We then asked whether the increased proliferation of SOX2^+^ cells correlated with changes in cyclin T1 expression. Therefore, we quantified cyclin T1^+^ cells within the SOX2⁺ population (Fig. S4E-F). Upon *MycER-OE*, we observed a significant 2.26±0.22-fold (n=3) increase in SOX2^+^ cells that were cyclin T1^+^ compared to control at P9 (Fig. S4F). Interestingly, P9 *MycER-OE* mice exhibited a significant 3.34±0.95-fold (n=3) increase in the density of proliferating EdU⁺ SOX2⁺ NEPs/Bg co-expressing cyclin T1 compared to controls (Fig. 3S). Similar results were observed when we administered tamoxifen at P10 and analyzed the brains at P12 (Fig. S4A-D, Fig. S4G-I). Overall, these findings indicate that *Myc* overexpression during late postnatal development, when endogenous cyclin T1 is expressed, enhances the proliferation of NEPs/Bg, supporting the presence of a functional relationship between MYC and cyclin T1 in promoting astroglia proliferation. Importantly, these results further suggest that combinatorial overexpression of *Myc* and *Ccnt1* could promote Bg proliferation in the adult cerebellum as a pro-regenerative stimulus.

### Transient overexpression of *Myc* and *Ccnt1* via modRNAs induces proliferation and delays differentiation in primary NEP cultures

Given the association of *Myc* and *Ccnt1* expression with NEP proliferation, and the decline in proliferative programs in the adult Bg, we aimed to establish whether ectopic overexpression of *Myc* and *Cnnt1* could promote proliferation and have the potential to facilitate regenerative processes. To enable transient overexpression akin to MYC expression observed in regenerative organs, we utilized modRNAs to overexpress *Myc* and *Ccnt1* together in NEPs and Bg (Fig. 4A)(*30, 37*). We have previously established the efficiency and efficacy of modRNA as gene delivery tools in the mouse heart(*30*), however, this has not been established for the brain.

**Figure 3.**
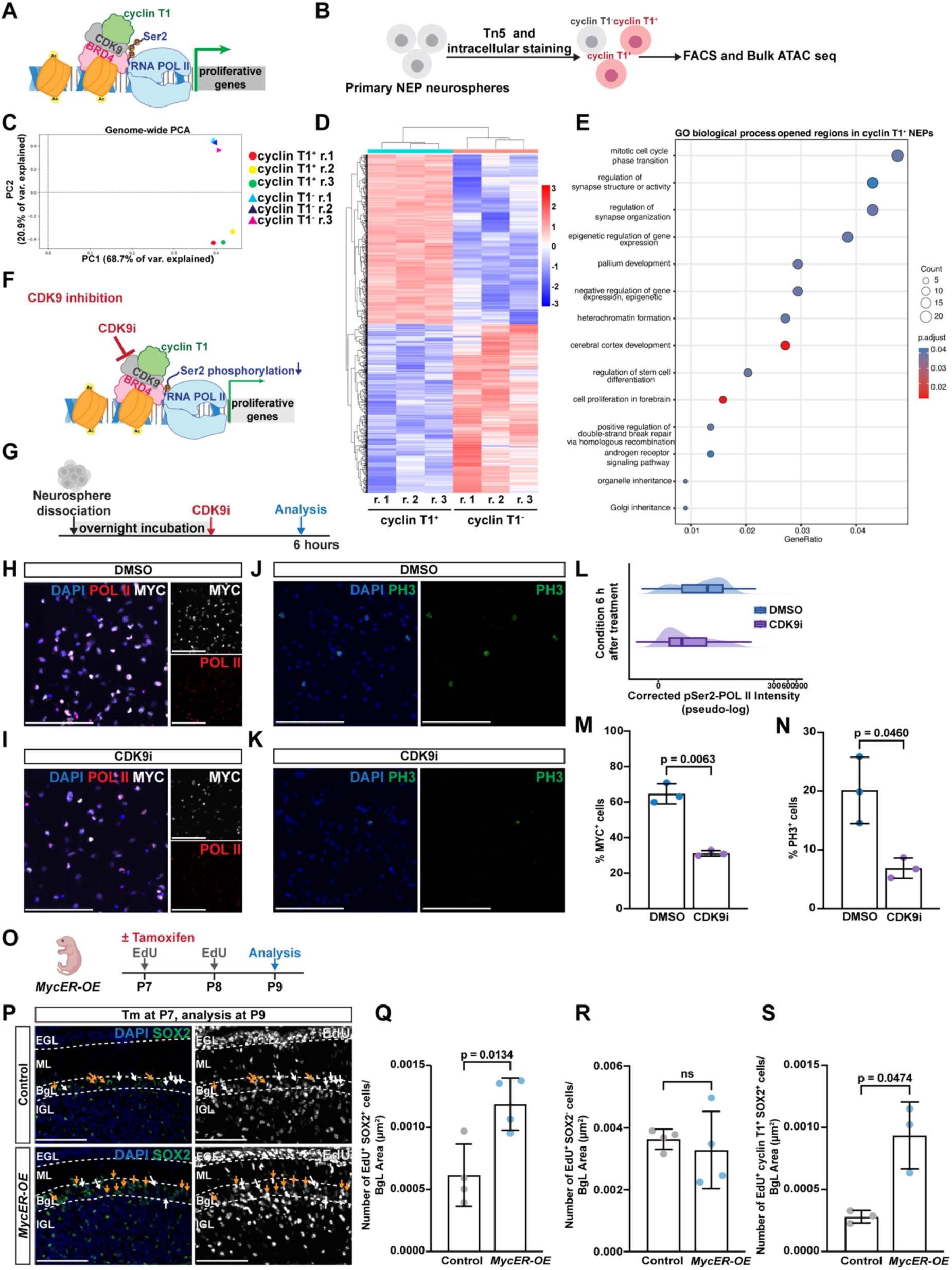
cyclin T1, through PTEF-β, promotes proliferation in NEPs, and *Myc* overexpression induces Bg proliferation in a cyclin T1-dependent manner. (A) Schematic of the PTEF-β complex’s role in transcription. **(B)** Experimental setup for CaTS-ATAC sequencing of cyclin T1^+^ primary NEP neurosphere cultures. **(C)** Principal component analysis (PCA) of the samples. **(D)** Hierarchical clustering of the differentially accessible regions in cyclin T1^+^ and cyclin T1^-^ NEPs. **(E)** Gene ontology (GO) analysis of differentially open regions in the cyclin T1^+^ cells. **(F)** Schematic of the target and effects of LDC000067 (CDK9i). **(G)** Experimental paradigm. **(H-K)** Immunofluorescent analysis of NEPs treated with CDK9i or DMSO (control) and analysed 6 hours later, for phosphorylated serine 2 polymerase II (POL II) and MYC (H, I) and phosphohistone H3 (PH3) (J, K). **(L)** Quantification of phosphorylated serine 2-POLII (pSer2-POL II) fluorescence intensity (n=3). **(M)** Analysis of the percentage of MYC^+^ NEPs after CDK9i treatment compared to the DMSO controls (Welch’s t-test, p=0.0063, n=3). **(N)** Analysis of the percentage of PH3^+^ NEPs after CDK9i treatment compared to the DMSO control (Welch’s t-test, p=0.0460, n=3). **(O)** Experimental paradigm. **(P)** Immunofluorescent analysis of EdU^+^ and SOX2^+^ cells in the BgL of control and *MycER-OE* mice at P9. Orange arrows indicate EdU^+^ SOX2^+^ cells; white arrows indicate EdU^+^ SOX2^-^ cells. **(Q-R)** Quantification of EdU^+^ SOX2^+^ cell density (Q) and EdU^+^ SOX2^-^ (R) in the BgL of P9 control and *MycER-OE* mice (Q: Welch’s t-test, p=0.0134: R: Welch’s t-test, p=0.6240, n=4). **(S)** Quantification of EdU^+^ cyclin T1^+^ SOX2^+^ cell density in the BgL reveals an increase in proliferating Bg that are positive for cyclin T1 in *MycER-OE* mice compared to control mice at P9 (Welch’s t-test, p=0.0474, n=3). mean±SD, except for (L), which shows the median. Scale bars: 50 μm. ML: molecular layer, BgL: Bergmann glia layer, E/IGL: external/internal granule layer, WM: white matter

**Figure 4.**
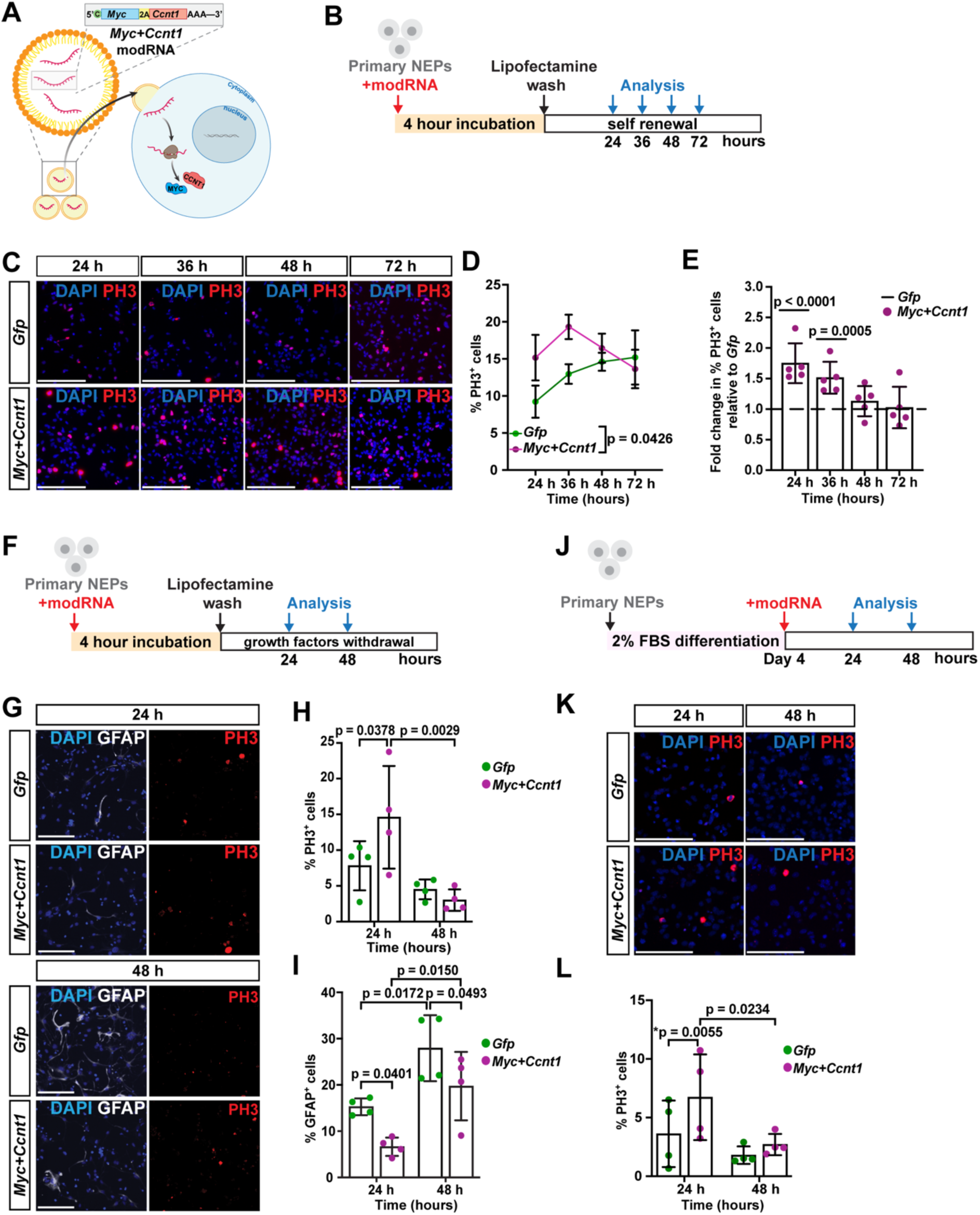
Combined overexpression of *Myc* and *Ccnt1* via modRNA induces a transient increase in NEP proliferation and delays glia differentiation *in vitro*. **(A)** Schematic of modified mRNA (modRNA) packaging (via lipofectamine) and transfection. **(B)** Experimental paradigm. **(C)** Immunofluorescent analysis for PH3 of the primary NEPs transfected with *Gfp* or *Myc+Ccnt1* modRNA at different times after transfection. **(D, E)** Quantification of the PH3^+^ cells after *Gfp* or *Myc+Ccnt1* modRNA transfection (Two-Way ANOVA, D: F_(1.809,14.47)_=4.080, p=0.0426; E: F_(3,32)_=6.49, p=0.0015; n=5). **(F)** Experimental paradigm **(G)** Immunofluorescent analysis for GFAP and PH3 of NEPs transfected with *Gfp* or *Myc+Ccnt1* modRNA after 24 or 48 hours. **(H-I)** Analysis of the percentage of PH3^+^ (H) or GFAP^+^ (I) cells after transfection with *Gfp* or *Myc+Ccnt1* modRNA (H: Two-way ANOVA, F_(1, 6)_=19.24, p=0.0046; I: Two-way ANOVA, F_(1, 6)_=22.04, p=0.0033, n=4). **(J)** Experimental paradigm. **(K)** Immunofluorescent analysis for PH3 of the differentiated NEPs transfected with *Gfp* or *Myc+Ccnt1* modRNA 24 or 48 hours after transfection. **(L)** Quantification of the percentage of PH3^+^ cells in differentiated NEPs after *Gfp* or *Myc+Ccnt1* modRNA transfection (Two-way ANOVA, F_(1, 6)_=9.595, p=0.0212; *paired t-test; p=0.0055; n=4). Multiple comparison tests are shown in the figure. mean±SD, except in D, where mean±SEM is shown. Scale bars: 50 μm.

To perform proof-of-concept analyses, we employed primary NEP neurosphere cultures to establish transfection efficiency and modRNA dosage. Following primary NEP neurospheres dissociation into single cells, we transfected cells with a *Gfp* modRNA and assessed GFP levels 24 h after transfection via flow cytometry (Fig. S5A-B). At all tested doses (0.25, 0.5, and 1 μg) *Gfp* modRNA resulted in >75% transfection (Fig. S5C), indicating efficient modRNA delivery to the majority of the cells even at low doses. Next, using synthetic modRNA encoding either endogenous mouse *Myc*, *Ccnt1 or Myc* and *Ccnt1* separated by a T2A sequence (referred to as *Myc+Ccnt1* modRNA)(*30*), we determined whether transient overexpression of *Myc* and *Ccnt1* could promote NEP self-renewal and proliferation *in vitro.* Primary NEP cultures were transfected with *Myc*, *Ccnt1, Myc+Ccnt1* or *Gfp* modRNA, and a limiting dilution neurosphere formation assay was performed and quantified at 7 days (Fig. S5D). Upon *Myc*, *Ccnt1* or *Myc+Ccnt1* modRNA treatment, neurosphere numbers were not changed when compared to the *Gfp* modRNA-transfected cells, suggesting that individual or combined overexpression of *Myc* and *Ccnt1* did not affect NEP’s *in vitro* self-renewal ability (Fig. S5E). However, the size of the neurospheres, which is an indirect readout for proliferation, was significantly increased following transfection with combined *Myc+Ccnt1* modRNA compared with *Gfp* (2.06±0.66-fold, n=4), while singly *Myc* and *Ccnt1* led to no difference (Fig. S5F). Together, these results show that the combinatorial overexpression of *Myc* and *Ccnt1* via modRNA induces NEP proliferation *in vitro*.

To better understand the effects of modRNA treatment on NEP proliferation and to define the temporal dynamics, we transfected primary NEPs with *Myc+Ccnt1* or *Gfp* modRNA and plated them as adherent cultures following modRNA incubation (Fig. 4B). NEP mitotic entry was assessed by PH3 immunofluorescence staining at 24, 36, 48, and 72 hours following modRNA transfection (Fig. 4C). As early as 24 hours after modRNA treatment, *Myc+Ccnt1*-modRNA transfection led to a 1.75±0.32-fold (n=5) increase in PH3^+^ cells compared to *Gfp* modRNA-transfected cells (Fig. 4D, 4E). This increase peaked at 1.51±0.26-fold at 36 hours and fell back to control levels between 48 and 72 hours post-transfection (Fig. 4D,4E). Together, these results suggest that the overexpression of *Myc*+*Ccnt1* via modRNA transiently increases NEP proliferation *in vitro*.

Next, we tested whether the increase in NEP proliferation *in vitro* was due to changes in their differentiation dynamics (Fig. 4F). Similar to the previous experiments, we observed a transient 1.86±0.91-fold (n=4) increase in the percentage of PH3^+^ cells following *Myc+Ccnt1* overexpression compared to the *Gfp* modRNA control (Fig. 4G-H). Importantly, at 24 hours, we detected a significant 2.49±0.84-fold (n=4) reduction in the proportion of GFAP^+^ cells in the *Myc+Ccnt1* modRNA*-*transfected cells when compared to the *Gfp* modRNA (Fig. 4I), suggesting a delay in glia differentiation. The proportion of GFAP^+^ cells in *Myc+Ccnt1* modRNA*-*transfected cells continued to be significantly lower than in *Gfp* modRNA-transfected cells at 48 hours (Fig. 4I). These findings suggest that following modRNA-mediated *Myc+Ccnt1* overexpression, primary NEPs increase their proliferation and can briefly delay their differentiation *in vitro*. To investigate whether *Myc+Ccnt1* modRNA could also promote proliferation in differentiated primary NEPs, we differentiated primary NEP neurospheres as adherent cultures for 4 days using 2% FBS (Fig. 4J)(*31*). We transfected with *Myc+Ccnt1* or *Gfp* modRNA and analyzed PH3^+^ cells 24 and 48 hours after treatment (Fig. 4K). 24 hours after *Myc+Ccnt1* modRNA treatment, we observed a 1.86±1.01-fold (n=4) increase in the percentage of PH3^+^ cells compared to the *Gfp-*transfected cells (Fig. 4L). However, at 48 hours, the percentage of proliferating cells treated with *Myc+Ccnt1* modRNA reached levels similar to the control (Fig. 4L), suggesting that *Myc+Ccnt1* overexpression can also transiently induce proliferation in differentiated primary NEPs. Together, these *in vitro* results suggest that *Myc+Ccnt1* modRNAs override differentiation cues and therefore could potentially induce Bg proliferation in the adult cerebellum.

### *Myc+Ccnt1* modRNA induces proliferation in adult cerebellum slice cultures *ex vivo*

To test the effects of the *Myc+Ccnt1* modRNA treatment in the adult cerebellum, we first established an *ex vivo* slice culture model using adult mouse cerebellar sections from 4-5 weeks old mice (Fig. S6A). GFP expression was detected throughout the transfected slices 24 hours after *Gfp* modRNA transfection, although transfection efficiency varied highly between sections (Fig. S6B). We next asked whether overexpression of *Myc* and/or *Ccnt1* via modRNAs could increase proliferation in the adult cerebellum. We treated adult cerebellar slices with the respective modRNAs and pulsed them with EdU every 12 hours until the experimental endpoint at 36 hours (Fig. S6A, S6C). Relative to the *Gfp* modRNA-treated slices, *Myc* or *Ccnt1* modRNA overexpression did not change the density of EdU^+^ cells (0.95±0.36-fold change relative to *Gfp* modRNA; n=4, Fig. S6D), consistent with previous *in vivo* and *in vitro* experiments. Interestingly, *Myc+Ccnt1* modRNA treatment resulted in a significant 2.55±1.64-fold (n=4) increase in the density of EdU^+^ cells in the adult cerebellar slice cultures compared to *Gfp* modRNA-treated samples (Fig. S6D). These results show that combined MYC and cyclin T1 activity can efficiently promote proliferation in the adult cerebellum *ex vivo*.

### *Myc+Ccnt1* modRNA transiently induces proliferation in the adult Bg, however, injury limits its effects

As a first step towards determining whether modRNA could efficiently transfect the cells in the adult cerebellum *in vivo,* and to characterize the spatial distribution of transfected cells following intracranial administration, we stereotactically injected *Gfp* modRNA to the cerebellar vermis of 4-5 weeks old wildtype mice (Fig. 5A). We then examined GFP expression in cerebellar sections 2 days after surgery. Immunofluorescent analysis revealed that *Gfp* modRNA specifically transfected Bg (S100β*^+^)* and the transfection was restricted to the injection site (Fig. 5B). We did not observe other cell types that were GFP^+^ *in vivo* (Fig. 5B). These findings indicate that modRNA can be successfully delivered into the cerebellum *in vivo,* with preferential targeting of Bg.

**Figure 5.**
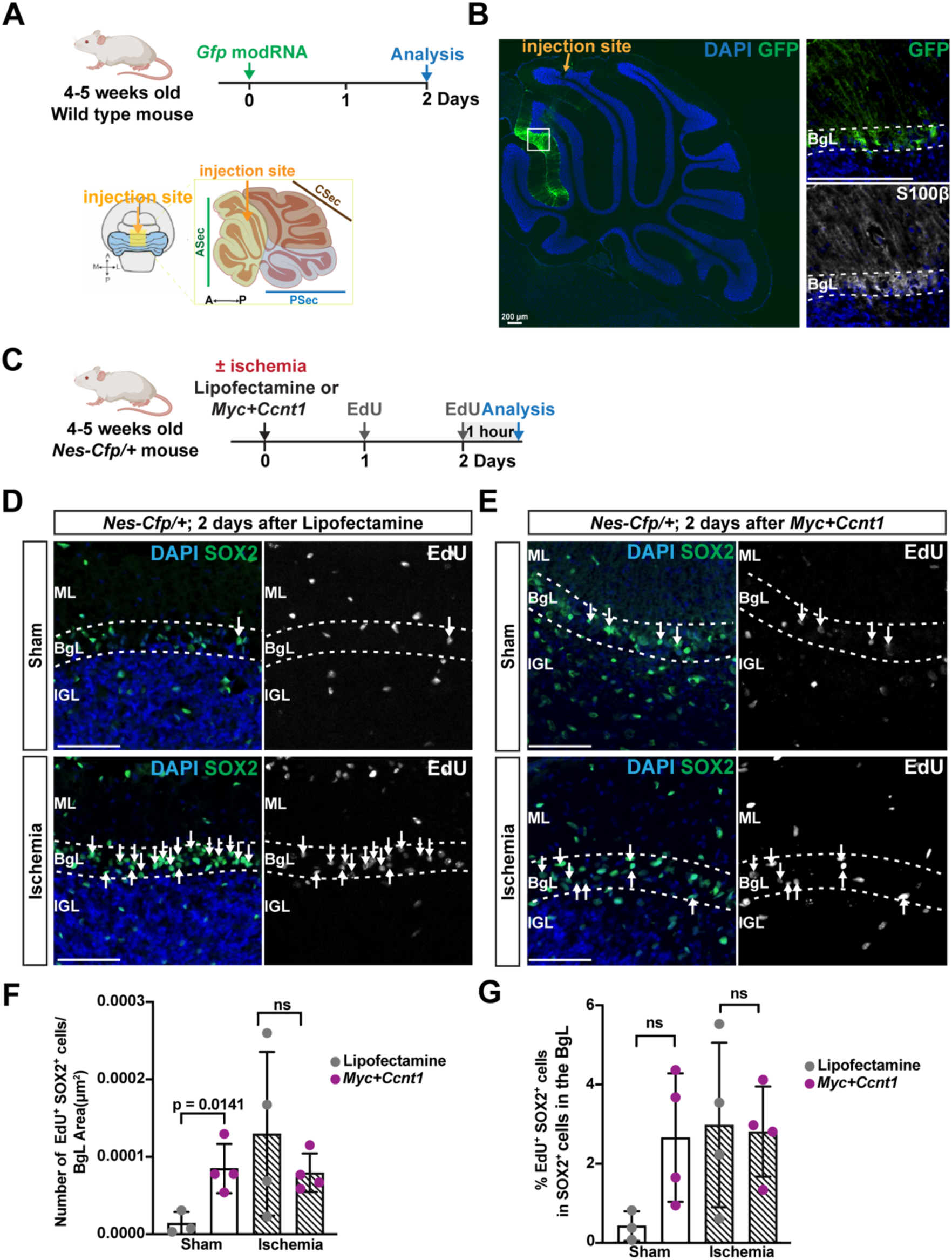
***Myc+Ccnt1* modRNA promotes Bg proliferation in the uninjured adult cerebellum but fails to further enhance proliferation following ischemic injury.** (A) Experimental paradigm and site of modRNA intracranial injection. (B) Immunofluorescent analysis of cerebella from 4–5-week-old mice injected with *Gfp* modRNA reveals GFP expression in Bg, marked by S100β expression. **(C)** Experimental paradigm. EdU was administered 24 hours after surgery and again 1 hour before brain collection. **(D, E)** Immunofluorescent analysis of sham and ischemic cerebella for EdU and SOX2 in the BgL of cerebella injected with Lipofectamine alone (D) or *Myc+Ccnt1* modRNA (E) at 2 days post-surgery. White arrows indicate proliferating EdU^+^ SOX2^+^ Bg. **(F)** Quantification of the density of EdU^+^ SOX2^+^ cells in the BgL in sham and ischemic cerebella injected with Lipofectamine or *Myc+Ccnt1* modRNA (Welch’s t-test; sham: p=0.0141, Lipofectamine n = 3, *Myc+Ccnt1* modRNA n = 4; ischemia: p = 0.4166, n = 4 per group). **(G)** Quantification of the percentage of EdU^+^ SOX2^+^ cells among the SOX2^+^ cells in the BgL in sham and ischemic cerebella injected with Lipofectamine or *Myc+Ccnt1* modRNA (Welch’s t-test; sham: p=0.0663, Lipofectamine n=3, *Myc+Ccnt1* modRNA n=4; ischemia: p=0.8929, n=4 per group). mean±SD. Scale bars: B: 200 μm, inset: 50 μm; D,E: 50 μm. ML: molecular layer, BgL: Bergmann glia layer, E/IGL: external/internal granule layer,

To determine whether *Myc+Ccnt1* modRNA could induce Bg proliferation *in vivo*, we stereotactically injected *Myc+Ccnt1* modRNA, Vehicle (Lipofectamine) or *Gfp* modRNA into the adult cerebellum of control 4-5-week-old *Nes-Cfp/+* sham or ischemic mice (Fig. 5C, Fig. S6E). We used a photothrombotic ischemic injury model as it mimics localized strokes at the vermis, as previously reported(*11, 38*), and intracranially injected modRNAs after inducing thrombosis (Fig. 5C, Fig. S6E). We then assessed proliferation via EdU administration every 24 hours, starting 1 day after surgery and 1 hour before collection 2 days after surgery, prior to analysis (Fig. 5C).

First, we quantified proliferation in adult cerebella 2 days after injection of *Gfp* modRNA or Lipofectamine (Fig. 5D, Fig. S6F). *Gfp* modRNA– and Lipofectamine-only-injected brains showed no significant changes in Bg proliferation (Figure S6G-H), therefore, we used the Lipofectamine-only condition as a control in the rest of the analyses. We observed that, under sham condition, *Myc+Ccnt1* modRNA treatment induced a 6.13±2.30-fold (n=4) increase in the density of proliferating Bg (EdU^+^ SOX2^+^) compared to Lipofectamine-only injected cerebella (Fig 5F). However, ischemic injury showed a similar density of proliferating Bg (0.61±0.19-fold change compared to Lipofectamine-only ischemia; n=4), which was not further increased by *Myc+Ccnt1* modRNA treatment (Fig. 5F). The percentage of proliferating Bg showed a similar trend (Fig. 5G). Together, these results show that *Myc+Ccnt1* modRNA induces Bg proliferation *in vivo*. However, the lack of an augmented effect under ischemic conditions suggests that the injury microenvironment limits *Myc+Ccnt1* modRNA effects on Bg proliferation.

Previously, we have shown that injury to the adult cerebellum induces upregulation of *Nes* in the Bg 4 days after ischemic injury, highlighting a reactive glia state(*11*). At 2 days after surgery, the density of Nes-CFP^+^ cells remained unchanged between the Lipofectamine and *Myc+Ccnt1* modRNA conditions in both sham and injured cerebella (Fig. S6K). Interestingly, the proliferative effects mediated by *Myc+Ccnt1* modRNA on the Bg were not observed in Nes-CFP^+^ cells (*Nes^+^* Bg), where the density and the proportion of proliferating Nes-CFP^+^ cells did not significantly increase in the *Myc+Ccnt1* modRNA-injected sham cerebella compared to the lipofectamine-only (Fig. S6L-M), suggesting that *Myc+Ccnt1* modRNA does not immediately promote *Nes* expression in Bg. Whether the absence *of Nes*^+^ Bg proliferation upon *Myc+Ccnt1* modRNA injection is due to technical limitations of targeting a rare population in the BgL or the inability of the *Myc+Ccnt1* modRNA to induce proliferation in a reactive glia state remains to be investigated. Together, these results suggest that *Myc+Ccnt1* modRNA promotes Bg proliferation *in vivo* under sham conditions. However, this pro-proliferative effect is attenuated upon injury, suggesting that the injury-associated microenvironment may limit *Myc+Ccnt1* modRNA-induced Bg proliferation.

### Inflammatory responses impair *Myc+Ccnt1* modRNA-induced proliferation

To investigate whether injury and/or *Myc+Ccnt1* modRNA injection changes the local microenvironment, we first quantified the IBA1^+^ cells (microglia and macrophages) around the injection site 2 days after injury following Lipofectamine, *Gfp* modRNA or *Myc+Ccnt1* modRNA injection in sham and ischemic brains (Fig. 6A-D). Under sham conditions, *Myc+Ccnt1* modRNA treatment increased the density of IBA1^+^ cells by 2.26±0.68-fold (n=4) compared to Lipofectamine-injected brains (n=3), and a similar increase was also observed following ischemic injury (Fig. 6E). Notably, within the *Myc+Ccnt1* modRNA-treated group, IBA1^+^ cell density did not differ significantly between sham and injured cerebella. The IBA1^+^ cells showed ameboid morphology following *Myc+Ccnt1* modRNA injection, suggesting activation (Fig. 6D)(*39*). Importantly, analysis of cerebella transfected with the *Gfp* modRNA did not show any increase in the IBA1^+^ cell density (Fig 6C, Fig. 6E), further indicating that the changes in the immune landscape were specifically associated with the *Myc+Ccnt1* modRNA treatment and not due to the potential immunogenic effects of modRNAs. Together, these results indicate that *Myc+Ccnt1* modRNA-transfected Bg indirectly induces a local immune response characterized by an increase in density and a change in the morphology of IBA1^+^ cells under both sham and ischemia conditions. Importantly, the comparable density of IBA1^+^ cells between sham and injured cerebella following *Myc+Ccnt1* modRNA treatment suggests that the reduced Bg proliferation following injury is not simply associated with an increase in microglia and macrophage density. Instead, it leads to the hypothesis that the changes in the inflammatory landscape with injury may contribute to attenuating *Myc+Ccnt1*-induced Bg proliferation.

**Figure 6.**
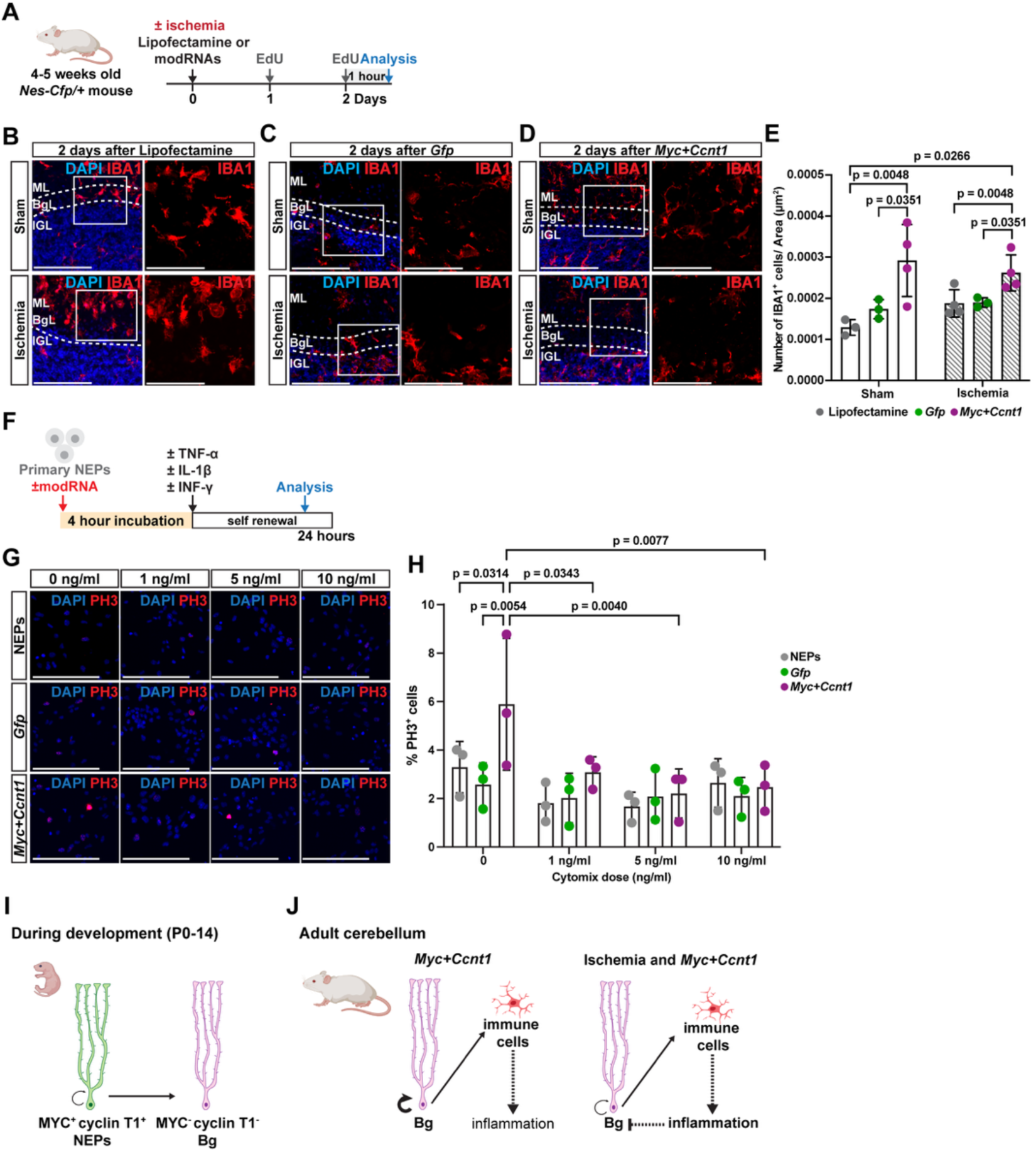
Injury-induced inflammatory signals limit the pro-proliferative response of Bg to *Myc+Ccnt1* modRNA *in vivo.* **(A)** Experimental paradigm. **(B-D)** Immunofluorescent analysis of IBA1^+^ cells in Lipofectamine-injected (B), *Gfp* modRNA-injected (C) and *Myc+Ccnt1* modRNA-injected (D) adult sham and ischemic cerebella, analysed 2 days after surgery. **(E)** Quantification of the density of IBA1^+^ cells in the sham or ischemic adult cerebellum following *Myc+Ccnt1* modRNA (sham: n=4, ischemia: n=4) compared with both Lipofectamine- (sham: n=3, ischemia: n=4) and *Gfp* modRNA-injected cerebella (sham: n=3, ischemia: n=4) (Two-way ANOVA, F_(2, 17)_=11.63,p=0.0007). **(F)** Experimental paradigm to test proinflammatory cytokines TNF-α, IL-1β, IFN-γ (cytomix) on primary NEP cultures. **(G)** Immunofluorescent analysis for PH3 on NEPs, 24 hours after exposure to the cytomix, following transfection with *Gfp* or *Myc+Ccnt1* modRNA or no transfection (NEPs) under varying cytomix concentrations (0, 1, 5, 10 ng/ml). **(H)** Quantification of the percentage of PH3^+^ cells 24 hours after treatment (Two-way ANOVA, F_(2,24)_=3.836, p=0.0358, n=3). **(I, J)** Schematic summary of the main findings and proposed working model of MYC and cyclin T1 activity during postnatal cerebellum development (P0-P14, I) and in the adult cerebellum following *Myc+Ccnt1* modRNA injection (J). Line thickness reflects the relative strength of the relationship shown, with thicker and thinner lines indicating increased and reduced processes, respectively. Solid lines indicate experimentally supported relationships, circular arrows indicate cell proliferation, and dashed lines represent additional potential relationships and mechanisms not directly investigated in this study. Multiple comparison tests are shown in the figure. mean±SD. Scale bars: 50 μm.

To test this hypothesis, we utilized *in vitro* primary NEP neurosphere cultures to establish whether inflammatory cytokines could interfere with *Myc+Ccnt1* modRNA function. Pro-inflammatory cytokines, such as tumor necrosis factor-alpha (TNF-α), interleukin-1 beta (IL-1β), and interferon-gamma (IFN-γ), have been shown to play crucial roles in the regulation of inflammatory signaling and immune responses, particularly after brain injuries(*40–42*). Therefore, we treated primary NEPs with an inflammatory cytokine mixture (cytomix) containing TNF-α, IL-1β, and IFN-γ at varying concentrations (1, 5, or 10 ng/mL) following transfection with *Gfp* or *Myc+Ccnt1* modRNA, or no treatment (NEPs) for 4 hours (Fig. 6F) and assessed NEP proliferation 24 hours after via PH3 immunofluorescent analysis (Fig. 6G). In *Myc+Ccnt1* modRNA-treated cells, the cytomix markedly reduced the percentage of PH3^+^ cells compared to *Myc+Ccnt1* modRNA-treated cells in the absence of the cytomix (1.97±0.45-fold decrease in 1ng/ml, n=3) (Fig. 6H). Interestingly, the proliferation of primary NEPs and *Gfp* modRNA-transfected cells was not altered by cytokine exposure (Fig. 6H). Together, these findings demonstrate that inflammation negatively affects the proliferative effect induced by the *Myc+Ccnt1* modRNA, suggesting that increased levels of inflammation in injured cerebella may be the limiting factor for MYC and cyclin T1-induced Bg proliferation (Fig. 6J).

## DISCUSSION

The limited regenerative capacity of the adult mammalian brain imposes a major healthcare challenge, highlighting the need for therapeutic strategies to promote regeneration. The age-dependent regenerative potential of the cerebellum provides a powerful model to study the cell-intrinsic and extrinsic barriers to neural progenitor and glia’s proliferative and neurogenic capacity. Here, we identified the absence of MYC and cyclin T1 expression as a driver of the age-dependent decline of cerebellar regeneration, particularly proliferation of injury-responsive glia. Importantly, we showed that combined overexpression of *Myc* and *Ccnt1* via modRNAs transiently induced NEP and Bg proliferation in the cerebellum. However, following ischemic injury and inflammatory cytokine expression, we observed diminished *Myc+Ccnt1* modRNA-mediated NEP/Bg proliferation. Together, our findings revealed a previously unrecognized mechanism in the brain by which MYC and P-TEFb promote astroglia proliferation and demonstrate the utility of modRNAs as a gene delivery tool for regenerative therapies in the brain.

Analysis of MYC and cyclin T1 expression in NEPs revealed an age-dependent decline as they differentiate into their progeny, Bg. Importantly, co-expression of MYC and cyclin T1, were associated with NEP proliferation, and only overexpression of both MYC and cyclin T1 was able to promote cell cycle in the cerebellar astroglia and NEPs. Additionally, expression of cyclin T1 in cerebellar neurons indicates functions of cyclin T1 beyond cell proliferation. Consistent with this, our CATS-ATAC-seq analysis of cyclin T1^+^ NEPs *in vitro* extended and confirmed cyclin T1 expression beyond cell proliferation of progenitor cells to a broader range of biological processes such as epigenetic regulation and stem cell differentiation. Mechanistically, this broader role may be linked to the function of cyclin T1 as a component of P-TEFb, which is recruited to chromatin through interactions with transcriptional regulators such as the epigenetic regulator BRD4 to promote transcriptional elongation of target genes, including *Myc*(*32*). Further analysis is needed to dissect the context-dependent roles of cyclin T1, particularly in cells with or without MYC expression. Genetic ablation of *Ccnt1* could further dissect the role of cyclin T1 in NEPs. However, investigating the consequences of complete loss of *Ccnt1*, particularly *in vivo,* remains challenging given its essential roles in transcription. Nevertheless, our findings highlight a link between MYC and cyclin T1 and cerebellar astroglia proliferation.

Any pro-regenerative therapy aimed at replacing lost cells in non-regenerative organs inherently requires potent cell-cycle-inducing signals to drive proliferation. MYC is the archetypal regulator of this process and is physiologically expressed across normal proliferative adult tissues(*13, 14, 37*). While aberrant, sustained MYC activity is well known to drive malignancies, including high-risk group 3 medulloblastoma in the cerebellum(*13, 30, 43–46*). The critical determinant for safe translation of regenerative therapies is not avoiding proliferative drivers, but ensuring their activity is localized and transient. ModRNA technology provides an ideal platform, enabling rapid, spatially restricted, and inherently transient protein expression without genomic integration. Although modRNAs have been widely deployed in vaccines, particularly for SARS-CoV-2(*47*), their application in regenerative medicine as controlled therapeutic tools are only beginning to emerge (*21, 22, 30*) and, most importantly, studies in the brain are limited. We previously demonstrated in the adult heart that transient, localized delivery of *Myc* and *Ccnt1* modRNA promotes functional recovery without inducing malignant transformation(*30*). Consistent with these findings, combined *Myc* and *Ccnt1* overexpression via modRNA promoted a transient but significant increase in primary NEP proliferation *in vitro*. Moreover, we observed a short delay in glia differentiation, a response consistent with the established developmental role of MYC in sustaining progenitor proliferation while delaying differentiation(*48*).

While our *in vitro* experiments allowed us to assess both the effects of *Myc+Ccnt1* modRNA-mediated overexpression in controlled conditions and where NEPs express these developmental genes, intracranial injection of modRNAs in the adult cerebellum provided a unique opportunity to investigate their effects within the more complex cellular environment of the adult mouse cerebellum. Through *Gfp* modRNA, we established that the modRNA preferentially transfects cells within the BgL, including *Nes^+^* Bg and Bg. Functional analyses *in vivo* revealed that *Myc+Ccnt1* modRNA treatment promoted Bg proliferation in the uninjured cerebellum but, upon ischemic injury, it did not enhance the proliferative response further, suggesting a limiting role of the injury microenvironment. The increased IBA1^+^ cell density following *Myc+Ccnt1* modRNA treatment in both sham and ischemic conditions raised the possibility that the *Myc+Ccnt1 modRNA*-induced Bg directly and/or indirectly alter the local inflammatory milieu, which may, in turn, influence their proliferation. The absence of an increase in IBA1^+^ cell density following *Gfp* modRNA delivery confirms that the observed immune response is specific to *Myc+Ccnt1* overexpression in Bg rather than modRNA delivery itself, consistent with the notion that the synthetic mRNA containing CleanCap M6 and N1-Methylpseudo-UTP nucleotide modifications limits mRNA immunogenicity.

Supporting a limiting role of inflammation in attenuating Bg proliferation *in vivo*, exposure of primary NEP cultures to a pro-inflammatory cytokine cocktail (cytomix) comprising TNF-α, IL-1β and IFN-γ impaired the pro-proliferative response mediated by the *Myc+Ccnt1* modRNA, without affecting the proliferation of *Gfp-*transfected or untreated NEPs. These findings point to the possible existence of an active inflammatory checkpoint that suppresses MYC-driven proliferation in the brain. We have not previously observed such a blockade in the adult heart, where *Myc+Ccnt1* modRNA successfully promoted cardiomyocyte proliferation(*30*), suggesting fundamental tissue-specific differences in how the injury microenvironment gates regenerative signaling. How pro-inflammatory cytokines disarm MYC at the molecular level remains an intriguing open question. Given the central role of MYC and P-TEFb in transcriptional elongation, cytokine signaling may interfere with MYC protein stability, chromatin recruitment, or P-TEFb availability, potentially through competition with inflammatory transcriptional regulators such as NF-κB, which directly interacts with CDK9 to drive inflammatory gene expression(*49*). Defining how inflammatory cues block MYC-driven transcription has implications that extend beyond regeneration: understanding this endogenous brake on MYC activity could also uncover tumor-suppressive mechanisms or therapeutic vulnerabilities in MYC-driven malignancies. However, dissecting the molecular crosstalk *in vivo* remains technically challenging due to the highly localized nature of the injury and modRNA injection site.

Previously, we demonstrated that Bg are responsive to injury, however, their proliferative and neurogenic potential was limited by the ischemic environment, despite activation of the SHH pathway(*11*). Whether combined SHH activation and the *Myc+*Ccnt1 modRNA treatment can overcome the blockade on regeneration remains an open question. Furthermore, it remains unclear whether the increase in Bg proliferation induced by the *Myc+Ccnt1* modRNA in the adult cerebellum is sufficient to promote reprogramming into a more progenitor/stem-like state and neuronal production. Further assessment of neural stem cell markers in *Myc+Ccnt1* modRNA-transfected Bg is needed. Moreover, while the treatment may stimulate Bg proliferation, it may not be sufficient to induce the expression of pro-neurogenic factors, such as *Ascl1*, which is required by the neonatal NEPs during adaptive reprogramming upon injury(*7*), but it is not normally expressed by the gliogenic-NEPs and Bg under homeostatic conditions.

Collectively, our study describes the function of MYC and cyclin T1 as an age-dependent and pro-proliferative mechanism. We propose a model where *Myc+Ccnt1* modRNA can induce transient Bg proliferation in the adult cerebellum; however, the efficiency of this response is highly affected by the immune and inflammatory microenvironment following ischemic injury. Thus, while our results establish modRNAs as a successful transient gene delivery tool to the brain and provide a proof-of-concept analysis of the pro-proliferative roles of *Myc* and *Ccnt1* in astroglia, they indicate that overcoming the brain’s inflammatory checkpoint will be essential. Looking ahead, the clinical translation of modRNA-based regenerative therapies for brain injury will likely require transient immunomodulation delivered alongside proliferative cues to safely unlock endogenous repair.

## Supporting information

Vanacore et al., supplementary materials

## Acknowledgements

We would like to thank Wilson and Bayin lab members for their feedback throughout the project. We would like to thank Dr Elisa Galliano for sharing resources and Joaquina Delás for the technical support with the CATS-ATAC-seq. We would like to thank the Gurdon Institute core facilities, Dept. of Pathology Flow Cytometry Core, Gurdon Animal Facility and Mia Watkins, Katie Butcher, Polly Seaton and the rest of the UBS team for their excellent support.

## Author contributions

G.V., N.S.B., conceptualization, formal analysis, writing original manuscript, reviewing and editing, G.V., M.M., I.G., C.A.P.B., A.S., J.B.C., investigation, data curation and analysis, G.V., C.H.W., N.S.B., funding acquisition, N.S.B supervision and project administration.

