## Supplementary material for "Harnessing MYC and cyclin T1 to promote astroglia proliferation and regenerative potential": Vanacore et al., supplementary materials

### MATERIAL AND METHODS

#### Animals

All the animal experiments were performed according to the protocols approved by Home Office Project License PP8035780. Animals were maintained on an outbred CD1 background (except for *MycER-OE*) and were housed on a 12-hour light/dark cycle and given access to food and water *ad libitum*. Both sexes were used for analyses.

The following mouse lines were used: *Nes-Cfp(1, 2)*, *Nes-Cre(3), Rosa26*$^{CAG\text{-}LSL\text{-}c\text{-}MycERT2}$ *(Gt(ROSA)26Sor*$^{tm3(CAG\text{-}MYC/ERT2)Gev}$*)(4)*.

We injected inducible *Nes-Cre; R26-MycERT2 (MycER-OE)* mice with 200 µg/g tamoxifen (Sigma) in vegetable oil via a single intraperitoneal injection (Fig. 1M, Fig. 3O, Fig. S4A). For proliferation analysis, 50 µg/g of EdU (Invitrogen 11590926, diluted in sterile PBS) was injected intraperitoneally at the described time points (Fig. 1M, Fig. 3O, Fig. 5C, Fig. S4A, Fig. S6E). Once experimental endpoints were reached, animals were systemically perfused with ice-cold PBS followed by 4% paraformaldehyde (PFA, Thermo Fisher Scientific, 043368.9M), under terminal anesthesia. After dissection, brains were fixed further for an additional 3 days in 4% PFA in PBS. Fixed brains were switched to 30% Sucrose (Merck, 1076511000) in PBS until sinking. Then, the brains were embedded in OCT (VWR, 361603E) for cryosectioning. Brains subject to *in vivo* injections were sectioned as 30 µm-thick sections. Neonatal brains were drop-fixed in 4% PFA at 4°C for up to 1 week and then switched to 30% Sucrose in PBS until sinking. The brains were then embedded in OCT blocks and sectioned as 14 µm-thick sections.

#### Photothrombotic injury

Ischemic stroke was performed according to a previously described protocol(*5*). Briefly, 4-6-week-old *Nes-Cfp/+* mice were anaesthetized (4% Isoflurane), and 150 µL of 20 mg/mL Rose Bengal (Sigma) was subsequently administered intraperitoneally, followed by an analgesic subcutaneous injection (0.1 mg/kg Buprenorphine). Animals’ heads were shaved, and a small skin incision over the cerebellum was made. A thin cold LED (Leica) light beam (2-3 mm in diameter) was shone over the vermis area for 15 min. modRNA was injected intracranially immediately after ischemic stroke induction. The incision was subsequently sutured, and the animals were taken to recovery, where analgesia was provided when necessary. Some animals received intracranial modRNA injection, directly after thrombus induction as explained below.

#### Intracranial injections

Surgeries were performed using aseptic techniques. 4-6-week-old wild-type or *Nes-Cfp/+* mice were anesthetized and administered pre-emptive buprenorphine at 0.1 mg/kg subcutaneously for analgesia per project license guidelines. Following shaving of the surgical area, mice were positioned in a rodent stereotaxic frame (World Precision Instruments), and anesthesia was maintained via a nose cone delivering isoflurane. A small midline skin incision was made to expose the skull overlying the cerebellum, and a craniotomy was performed using an electric dental drill equipped with a ball burr.

Glass micropipettes made from glass capillaries (World Precision Instruments, diameter: 1.14 mm) using a programmable micropipette puller (P-2000, Sutter Instrument Co., USA) were used for injection. The resulting micropipettes were connected to an automated microinfusion pump (Hamilton) for delivery. A total volume of 3.6-3.8 µL of the injection mix was injected into the anterior vermis of the cerebellum at an approximate stereotaxic Z-position of 2.7–2.9 mm and an infusion rate of 1,000 nL/min. Following infusion, the glass micropipette was pulled out, and the skin incision was sutured. Mice were subsequently transferred to a recovery area, monitored during recovery from anesthesia and provided with additional analgesia when necessary.

#### Primary NEP neurosphere cultures

Cerebella from P1 Swiss Webster pups were dissected and dissociated using Accutase (Thermo Fisher, A1110501) for 10 min at 37°C. Once a single cell suspension was obtained, cells were washed with NSC media [Neurobasal (Thermo Fisher, 10888022) with 1x B27 (Thermo Fisher, A3353501), 1x N2 (Thermo Fisher, 11520536), 2 mM L-glutamine (Thermo Fisher, A2916801), 1x non-essential amino acids (Thermo Fisher, 11140035) and 100 U/mL penicillin-streptomycin (Thermo Fisher, 15140122)] and directly plated to form neurospheres on ultra-low attachment plates and they were maintained with 20 ng/mL of EGF (Fisher Scientific, PMG8041) and FGF2 (Qkine, Qk042-0500). Growth factors were supplemented every other day, and media were changed weekly. Primary cultures with <25 passages were used.

#### *In vitro* differentiation

Eight-well Ibidi chambers (Thistle Scientific, IB-80806) were coated with 300 µL poly-D-lysine (Thermo Fisher, A389040) per well for 2 hours at 37°C. Plates were rinsed with PBS +/+ ($+Ca^{2+}$ and $+Mg^{2+}$; Thermo Fisher 14040091) and incubated with laminin (Merck, L2020) at 2 $µg/cm^2$, diluted in PBS +/+. The plates were stored at 4°C until cell seeding. Plates were incubated for >1 hour at 37°C and washed once with PBS +/+ prior to cell seeding.

Neurospheres were dissociated with Accutase (Thermo Fisher, A1110501), rinsed with NSC media, and seeded into the coated wells at 200,000 $cells/cm^2$ density. Cells were kept in self-renewing conditions (NSC media + growth factors) overnight and then switched to differentiation media [NSC media with 2% fetal bovine serum (FBS, Thermo Fisher, 10438026). The differentiation media was changed every other day and on the day before fixation. Cells were fixed at room temperature for 15 min using 4% PFA and washed three times with 1xPBS. Fixed cells were stored at 4°C until immunofluorescent analysis.

#### modRNA formulation

For *eGFP*, *Myc*, *Ccnt1* and *Myc-Ccnt1* (Supplemental Table 3) modRNA synthesis, 1 μg template plasmid was linearized using AgeI (NEB, R3552S) restriction enzyme according to the manufacturer’s instructions. Reactions were purified using Monarch Spin PCR & DNA Cleanup Kit (NEB, T1130) according to the manufacturer’s instructions. The template was amplified, and Poly (A) tail (Supplemental Table 3) was introduced using Phusion High-Fidelity DNA Polymerase (NEB, M0530), with reactions again purified using Monarch Spin PCR & DNA Cleanup Kit.

For *in vivo* experiments, modRNA was synthesized using HiScribe T7 High Yield RNA Synthesis Kit (NEB, E2040) with 1 μg of DNA template used per 20 μL reaction with a ribonucleoside mix containing 10 mM CleanCap M6 (TriLink, N-7453), 10 mM each of ATP, CTP, GTP, N1-Methylpseudo-UTP (NEB, N0431S), and 5 mM DTT.

For *in vitro* experiments, modRNA was synthesized using MEGAscript T7 Transcription Kit (Invitrogen, AM1333) with 1.6 μg of DNA template used per 40 μL reaction with a ribonucleoside mix containing 10 mM ARCA (NEB, S1411), 2.7 mM GTP, 8.1 mM ATP, 8.1 mM CTP, and 2.7 mM N1-Methylpseudo-UTP (Trilink, N-1081).

After 6 h of incubation at 37°C, ARCA-capped products were treated with TURBO DNase for 15 min, and M6-capped products were treated with 2 μL DNase (NEB, M0303) for 30 min at 37°C. After DNase treatment, ARCA-capped and M6-capped products were purified using the MEGAclear kit (Invitrogen, AM1908) and Monarch Spin RNA Cleanup Kit (NEB, T2050), respectively, according to the manufacturer’s instructions. For ARCA-capped modRNA, it was treated with Antarctic Phosphatase (NEB, M0289) for 1 hour at 37°C and re-purified with the MEGAclear kit. The concentration was quantified using a NanoDrop spectrometer (Thermo Scientific), and RNA size and integrity were evaluated using agarose gel electrophoresis.

#### modRNA transfection in combination with other *in vitro* treatments

Primary NEP neurospheres were dissociated into single-cell suspensions as described above. ModRNA transfection was performed using Lipofectamine RNAiMAX Transfection Reagent (Thermo Fisher, 13778030), following an adapted version of the manufacturer's reverse transfection protocol. Briefly, Opti-MEM (Thermo Fisher, 31985070) and Lipofectamine RNAiMAX were brought to room temperature prior to preparation of the transfection mixture. For transfection of 50,000 cells per well (corresponding to approximately 50% confluence), 1 µg of modRNA and 1.5 µL of Lipofectamine RNAiMAX were added to 100 µL of Opti-MEM in an ultra-low attachment 24-well plate (Corning), gently mixed and incubated for 10 min at room temperature to allow the formation of lipid–modRNA complexes. Freshly dissociated NEPs were subsequently added to the transfection mixture in 500 µL of NSC medium without penicillin–streptomycin. Following a 4 hour incubation at 37°C, cells were centrifuged at 500× g for 5 min and washed with NSC media to remove residual transfection complexes. Transfection reactions were scaled according to the manufacturer's instructions.

For limiting dilution assays, modRNA-transfected NEPs were plated at 600 cells/ well in ultra-low attachment 96-well plates (Corning) in NSC media containing growth factors. An average of 12 wells were analyzed over the course of 7 days with growth factors supplemented every other day.

2D NEP cultures were established using eight-well chambers coated with poly-D-lysine and laminin, as described above. For NEP proliferation assays, modRNA-transfected NEPs were seeded at a density of 50,000 cells/$cm^2$. Cells were maintained in NSC media in the presence or absence of growth factors and analyzed at the indicated time points, according to the experimental paradigm (Fig. 4B, Fig. 4F). For the LDC000067 (CDK9i; Selleck, S7461) assay, cells were seeded at a density of 100,000 cells/$cm^2$. The cells were left overnight in NSC media supplemented with growth factors. Following overnight incubation, the media was replaced with fresh NSC media containing FGF2 and EGF as well as 1 µM CDK9i or 0.1% DMSO (Merck, D5879) for 6 hours.

For inflammatory cytokine (cytomix) experiments, modRNA-transfected NEPs were seeded at a density of 50,000 cells/$cm^2$ and maintained under self-renewal conditions (NSC media+growth factors) in the presence or absence of a pro-inflammatory cytokine cocktail comprising TNF-α (ThermoFisher, 31501A-20UG), IL-1β (ThermoFisher, 21111B-10UG) and IFN-γ (ThermoFisher, 31505-20UG) prepared at different concentrations (1, 5, 10 ng/mL) and diluted with 0.1% BSA in PBS.

For *in vitro* differentiation assays, NEPs were cultured under differentiation-inducing conditions in NSC medium supplemented with 2% FBS at 200,000 cells/ $cm^2$ for 4 days, as described above. Differentiated cells were subsequently incubated with a modRNA mixture scaled up according to the manufacturer’s instructions and incubated for 4 hours. Following incubation, cells were rinsed with NSC media and maintained according to the experimental timeline in NSC media without growth factors.

Once the experimental endpoint had been reached, cells were fixed at room temperature for 15 min using 4% PFA and washed three times with 1x PBS. Fixed cells were stored at 4°C until immunofluorescent analysis.

#### ModRNA packaging for intracranial injections

For intracranial delivery, modRNA was packaged with Lipofectamine RNAiMAX (Thermo Fisher, 13778030) according to the manufacturer’s instructions. Briefly, Opti-MEM (Thermo Fisher, 31985070) and Lipofectamine RNAiMAX were first brought to room temperature and then used for the preparation of the injection mixture. Each injection mix injected in the experimental groups contained 5 µg of modRNA (*Gfp* or *Myc+Ccnt1* modRNA) and 0.3 µL of Lipofectamine RNAiMAX in 20 µL of Opti-MEM. The Lipofectamine-only group was subject to an injection mix prepared identically but without modRNA addition.

#### *Ex vivo* slice cultures

Brains were dissected from 4–5-week-old mice and embedded in 4% UltraPure Low Melting Point Agarose (Thermo Fisher Scientific, 16520050) prepared in sterile 1x PBS and maintained at 42°C before embedding. Agarose blocks were sectioned using a vibratome (Leica VT1200S) to obtain 200 µm-thick sections, which were collected in Neurobasal medium (Thermo Fisher Scientific, 10888022). Following sectioning, cerebellar slices were isolated and transferred onto membrane inserts in six-well plates (Millicell, PICM0RG50). Slices were maintained in NSC media supplemented with 20 ng/mL each of EGF (Fisher Scientific, PMG8041), FGF2 (Qkine, Qk042-0500), BDNF (Qkine, Qk050-0025) and GDNF (Qkine, Qk051-0025) and incubated at 37°C for 1 hour to allow attachment to the membrane inserts. Following incubation, the media was replaced with NSC media supplemented with EGF, FGF2, BDNF and GDNF but without penicillin–streptomycin. For each insert, a transfection mixture containing 3 µg of modRNA and 1.5 µL of Lipofectamine RNAiMAX (Thermo Fisher, 13778030) in 100 µL of Opti-MEM (Thermo Fisher, 31985070) was gently pipetted directly onto the surface of the slices. Following a 3 hour incubation at 37°C, slices were washed with NSC media to remove residual transfection complexes and subsequently maintained at 37°C in NSC media supplemented with growth factors until analysis.

To assess cell proliferation, the culture media was replaced every 12 hours with fresh NSC media supplemented with growth factors and EdU (Invitrogen, 11590926, stock solution prepared in DMSO, diluted 1:1000) until fixation. *Ex vivo* slices were fixed in 4% PFA for 20 min, washed three times with PBS and stored in PBS at 4°C until immunofluorescence staining.

#### Immunofluorescent analysis

The antibodies used for immunofluorescent analyses are summarized in Supplementary Table 4. Briefly, slides were warmed at room temperature and washed once with PBS. After a 1 hour incubation at room temperature with the blocking buffer containing 5% Bovine Serum Albumin (BSA, Merck Life Science, A9418-50G) in PBS-T (PBS with 0.1% Triton-X), samples were incubated with primary antibodies diluted in blocking solution at 4°C overnight (Supplementary Table 4). Slides were then washed with PBS-T (3 x 5 min) and incubated with fluorophore-conjugated secondary antibodies (1:500 in blocking buffer, Invitrogen). DAPI (Sigma-Aldrich, MBD0015-1ML) was used to label the nuclei, and the slides were mounted with Fluoro-Gel mounting media (EMS, 17985-10). Slides were kept in the dark and at 4°C until imaging. To detect EdU, a Click-it EdU assay with Sulfo-Cyanine5 azide (Lumiprobe Corporation, A3330) was used.

Immunostaining of *ex vivo* slice cultures was performed as described above on the inserts, with prolonged modifications to antibody incubation (48 hours for primary antibody and overnight for secondary) and washing times (1 hour/wash) with PBS-T (PBS containing 0.3% Triton X-100).

#### Imaging and image analysis

Images were collected using a Zeiss LSM880 confocal or Andor BC43 CF confocal microscope. Images were processed using ImageJ Software (NIH).

For each quantification, three midline parasagittal sections/brain with a focus on lobules 3 and 4 were analyzed, and data were averaged. For the intracranial injection model, five sections from the vermal central zone at the injection site were analyzed, and data were averaged. For experiments involving 2D cultures, we acquired three to six images per well, with one to two wells per condition, across >3 independent experiments. Quantifications were carried out manually using the ImageJ/Fiji Cell Counter plugin (NIH).

#### Intracellular cell staining and flow cytometry analysis

Intracellular cell staining was performed according to a previously described protocol(*6*). Single-cell suspensions were obtained from either freshly dissected P1 cerebella (*in vivo* samples) or primary NEP cultures (*in vitro* samples), as described above. For *in vivo* samples, four P1 cerebella were pooled and dissociated, whereas approximately 800,000 cells from primary NEP cultures were used for *in vitro* analyses. Following dissociation with Accutase (Thermo Fisher Scientific, A1110501), cells were washed with NSC media and collected in 1.5 mL LoBind Eppendorf tubes (10051232). Cells were centrifuged at 500 × g for 4 min, and the resulting pellets were resuspended in 100 µL of 4% PFA and incubated for 10 min at room temperature with gentle shaking. Following fixation, cells were washed with PBS to remove residual PFA and resuspended in 500 µL of blocking buffer consisting of 0.5% BSA and 0.1% Triton X-100 in PBS. Cells were incubated in blocking buffer for 10 min on ice, followed by incubation with primary or directly conjugated antibodies (Supplementary Table 4) diluted in blocking buffer for 1.5 hours at room temperature, protected from light. Following antibody incubation, cells were washed with the blocking buffer and, when necessary, incubated on ice for 40 min with secondary antibodies (1:2000 in blocking buffer, Invitrogen). Following secondary antibody incubation, cells were washed with blocking buffer and resuspended in 200 µL of PBS for analysis on a CytoFLEX S (Beckman Coulter).

#### CaTS-ATAC (Crosslinked and TF-Sorted ATAC-seq)

##### Sample preparation

Primary NEP neurospheres were dissociated with Accutase (Thermo Fisher Scientific, A1110501) at 37°C, cells were washed with NSC media and collected in 1.5 mL LoBind Eppendorf tubes (10051232). Approximately 800,000 cells from primary NEP cultures were used for intracellular staining and CaTS-ATAC. Cells were subsequently fixed with 100 µL of 4% PFA and incubated for 10 min at room temperature with gentle shaking. Following fixation, cells were resuspended in 25 µL of 2M Glycine (Sigma, G8898) for 5 min at 4°C with rotation to quench fixation. Analysis was performed in triplicates.

##### Tn5 transposition

Transposition was carried out and adapted from the OMNI-ATAC and Delás protocols(*6, 7*). Briefly, cells were resuspended in cold ATAC resuspension buffer (10 mM Tris-HCl pH 7.4, 10 mM NaCl, and 3 mM MgCl2 in water) containing 0.1% Igepal CA-630 Sigma, I8896-100ML), 0.1% Tween-20 (Sigma, P9416-100ML), and 0.01% digitonin (Promega, G9441), and incubated on ice for 3 min. 1 mL of RSB with 0.1% Tween-20 was then added, and samples were spun for 10 min at 2000 g and 4°C. The samples were then resuspended in 1 mL of ATAC mix (2x TDE buffer (Diagenode, C01019043-1000), 50 µL TDE (Diagenode, C01070012-200), 0.01% digitonin, 0.1% Tween-20 and 330 µl of PBS). Transposition was carried out at 37°C with 1000 rpm shaking for exactly 30 min. The reaction was stopped with 30 µL of 0.5 M EDTA, spun at 2000g for 5 min at 4°C and intracellular staining was carried out as described above.

##### FACS and DNA isolation

Samples were processed in a BD FACSAria III. On average, the top and bottom 20% of the cells were sorted, with roughly 500 to 2,000 cells of each population sorted into 1.5 mL LoBind tubes with PBS. Sorted cells were spun for 10 min at 3000 g and 4°C and resuspended in Reverse crosslink buffer (50 mM Tris-HCl pH 8, 0.5% Tween-20, 0.5% Igepal CA-630) containing 1 µL of 20 mg/mL Proteinase K (Ambion, AM2546) and incubated overnight at 65°C at 300 rpm. The following day, samples were spun down, and DNA was isolated using the DNA Clean-up and Concentrator kit (Zymo, D4013) per the manufacturer’s instructions. DNA was eluted and stored at -20°C until ready to be processed.

#### Bulk ATAC-sequencing analysis

Library preparation was performed according to previously described protocols(*7*). The bulk ATAC libraries were sequenced by the Gurdon Institute NGS core as 61-base-pair end reads on an Illumina NovaSeq 6000. We assessed sequencing quality with FastQC (v0.11.9) and concatenated the L1 and L2 reads. The reads were mapped to GRCm39 using Bowtie2 (v2.4.4) using the following parameters: --very-sensitive-local --no-mixed --no-discordant --dovetail --phred33 -I 10 -X 700. The SAM files were converted into BAM files using samtools (v1.13) view with the following parameters: -Sb -F 4 -f 3. The BAM files were then sorted and indexed using samtools (v1.13) view and sort. Duplicates were removed with Picard Tools v3.4.0 MarkDuplicates (REMOVE_DUPLICATES=true). The ENCODE mm10 blacklist (v2) was converted to mm39 with UCSC liftOver and reads overlapping blacklisted regions were discarded with BEDTools (2.31.11). Enriched regions were called per sample with MACS2 (2.2.7.1) (-f BAMPE -g mm --keep-dup all -q 0.05), and any peaks overlapping the blacklist were removed. A consensus peak set (25,288 peaks) was built by merging the peaks from all six samples with BEDTools merge. Genome browser tracks were generated from the blacklist-filtered BAMs with deepTools (3.5.6) bamCoverage (10 bp bins, read extension, blacklist masking), scaled by the inverse of the DESeq2 size factors. Sample similarity was assessed with deepTools multiBigwigSummary, plotPCA, and plotCorrelation (Pearson). Signal around consensus and differential peaks (±2 kb from the peak centre) were visualised with computeMatrix and plotHeatmap. Reads were counted over the consensus peaks with GenomicAlignments::summarizeOverlaps in R (4.2.3), and peaks with fewer than 10 total reads were excluded.

Differential accessibility between cyclin $T1^{+}$ ($n=3$) and cyclin $T1^{-}$ ($n=3$) samples was tested with DESeq2 (1.50.2) (design ~ condition, Wald test) with apeglm log2fc shrinkage. Peaks with an adjusted $p\text{-value}<0.1$ and $|\text{log2fc}|>0.5$ were categorised as differentially accessible. Differential peaks were clustered hierarchically (complete linkage, Euclidean distance) on row-scaled log2-normalized counts with pheatmap (1.0.8). Peaks were annotated with ChIPseeker (1.46.1) (promoter defined as ±3 kb of the TSS) using a TxDb built from the NCBI RefSeq GRCm39 annotation (GCF_000001635.27) with txdbmaker (1.6.2), and gene symbols from org.Mm.eg.db (3.18). Genes assigned to differential peaks were tested for Gene Ontology enrichment (Biological Process) with clusterProfiler (4.10) (Benjamini–Hochberg adjustment, adjusted $p<0.05$).

#### scRNA-seq analysis

A previously published scRNA-seq dataset of FACS-isolated Nes-$CFP^{+}$ cells from postnatal day (P)1, P2, P3, and P5 mouse cerebella was analyzed(*8*). Specifically, all NEPs subset described in Christensen et al., 2025 (*8*) were used for this analysis. The initial dataset that Christensen et al. (*8*)used can be found in Pakula et al., 2025(*9*).

Analyses were performed in R v4.3.3 using Seurat v5(*10*). As previously described, ependymal, mesenchymal, microglial, oligodendrocyte clusters, and the granule cell progenitor clusters were excluded. The remaining clusters were kept as the all-NEP subset(*8*). The subset was re-integrated across samples, re-normalized, re-clustered (dims 1:30, resolution 0.9), and visualized with UMAP (dims = 1:40, seed.use = 888). UMAP plots of cell type annotation, timepoint, and cell cycle phase, and feature plot of *Sox2* expression (SCT assay), were generated with Seurat’s DimPlot() and FeaturePlot() and ggplot2 v4.0.3. Cell cycle was assigned using CellCycleScoring()(*11*).*Ccnt1* expression (SCT-corrected counts) was compared across different cell cycle phases using a one-way ANOVA with Tukey’s HSD post hoc test.

#### Statistical analysis

Statistical analyses were conducted using GraphPad Prism. Quantitative data are expressed as the mean ± standard deviation (SD), unless indicated otherwise. Sample sizes for biological replicates and the statistical tests applied to each dataset are specified in the corresponding figure legends, main text and statistical summary table, as appropriate. One-way and Two-way ANOVA analyses were followed by Tukey’s multiple comparisons test. All t-tests were two-tailed, and p-values are indicated in the corresponding figures and figure legends. A comprehensive overview of the statistical analyses is provided in Supplementary Table 5.

### Data and code availability

CATS-ATAC-seq data have been deposited in GEO under the accession number GSE356131.

Scripts used for data analysis are available on GitHub: https://github.com/BayinLab

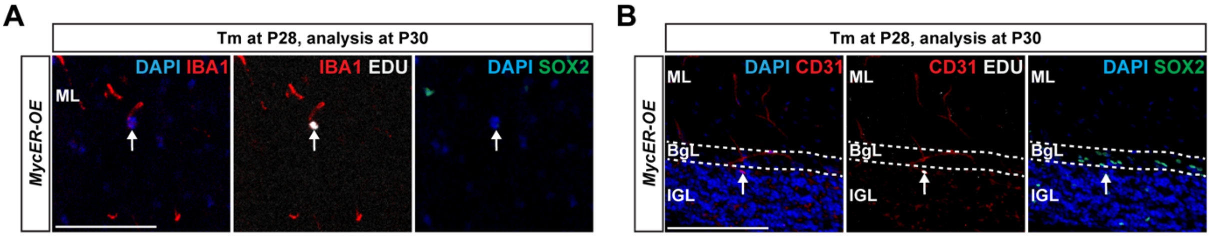


**Figure S1. Proliferating $SOX2^{-}$ cells in *MycER-OE* mice consist of $IBA1^{+}$ microglia and $CD31^{+}$ vascular cells.**

**(A)** Immunofluorescent analysis of $EdU^{+}$ and $SOX2^{-}$ cells in cerebellar sections from P30 *MycER-OE* mice shows co-expression with the immune cell marker IBA1. **(B)** Immunofluorescent analysis of $EdU^{+}$ and $SOX2^{-}$ cells in the cerebellum of P30 *MycER-OE* mice shows co-expression with the endothelial cell marker CD31. Scale bars: 50 µm.

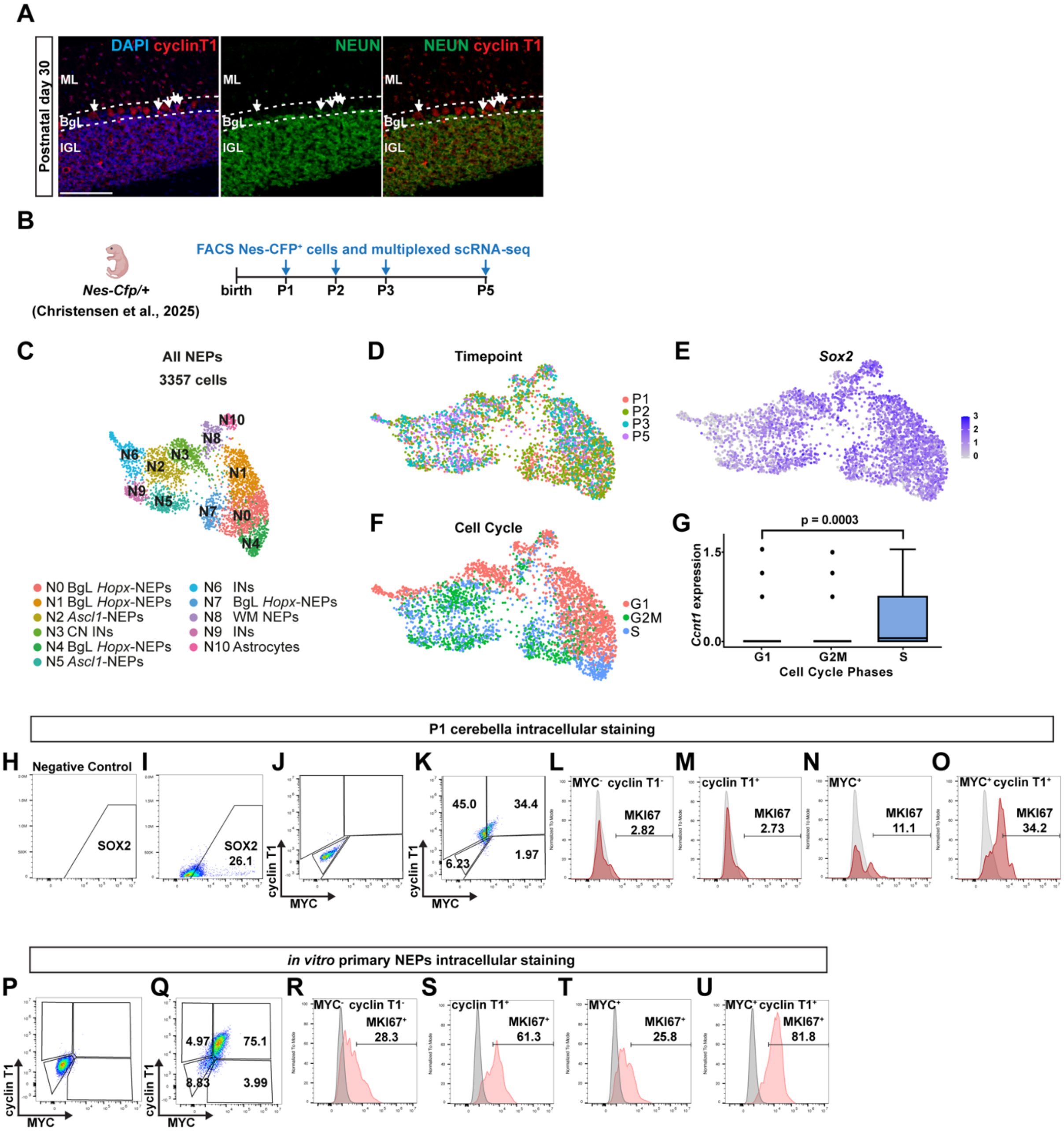


**Figure S2. *Ccnt1* expression marks proliferative NEPs in the developing cerebellum.**

**(A**) Immunofluorescent analysis of P30 mouse cerebellar sections for cyclin T1 and the neuronal marker NEUN shows that cyclin T1 is highly expressed in neurons. White arrows indicate cyclin T1$^+$ NEUN$^+$ neurons in the BgL. **(B)** Experimental design for the scRNA-seq analysis of the previously published NEP dataset generated from FACS-isolated Nes-CFP$^+$ cells from P1, 2, 3, and 5 *Nes-Cfp/+* mouse cerebella from Christensen *et al.*, 2025(*8*). **(C)** Uniform manifold approximation and projection (UMAP) visualization of all NEPs (3,357 cells). **(D)** UMAP visualization of all NEPs according to developmental timepoints (P1, 2, 3, 5). **(E)** UMAP projection of normalized expression of the NEP marker gene *Sox2.* **(F)** UMAP projection of all NEPs by transcriptional cell cycle score. **(G)** Analysis of the cell cycle score in all NEPs suggests that *Ccnt1* expression was higher in cells in the S phase of the cell cycle (One-way ANOVA, $F_{(2,3356)}=5.34$, $p<0.0048$). **(H, I)** Representative flow cytometry plots showing the gating strategy for intracellular staining for SOX2, MYC, cyclin T1 and MKI67 on cells isolated from the freshly dissected P1 mouse cerebellum. Cells were first gated according to SOX2 expression. **(J, K)** Flow cytometry plots showing the gating strategy of previously gated $SOX2^{+}$ cells from P1 cerebella according to MYC and cyclin T1 expression. Cells were gated according to the control $SOX2^{+}$ cells negative for MYC and cyclin T1 expression (J). **(L-O)** Representative flow cytometry histograms of proliferation, marked by MKI67 expression, in different cell populations: $MYC^{-}$ cyclin $T1^{-}$ (L), cyclin $T1^{+}$ (M), $MYC^{+}$ (N) and $MYC^{+}$ cyclin $T1^{+}$ (O). Proliferation was assessed against the $MYC^{-}$ cyclin $T1^{-}$ cell population in the negative control (grey histogram). **(P, Q)** Representative flow cytometry plots showing the gating strategy for intracellularly stained primary NEP cultures derived from P1 mice cerebella. Cells were gated according to the negative control (P) and MYC and cyclin T1 expression. **(R-U)** Representative flow cytometry histograms of proliferation, marked by MKI67 expression, in different cell populations: $MYC^{-}$ cyclin $T1^{-}$ (R), cyclin $T1^{+}$ (S), $MYC^{+}$ (T) and $MYC^{+}$ cyclin $T1^{+}$ (U). Proliferation was assessed against MKI67 expression in the $MYC^{-}$ cyclin $T1^{-}$ cell population of the negative control (grey histogram). Scale bars: 50 µm.

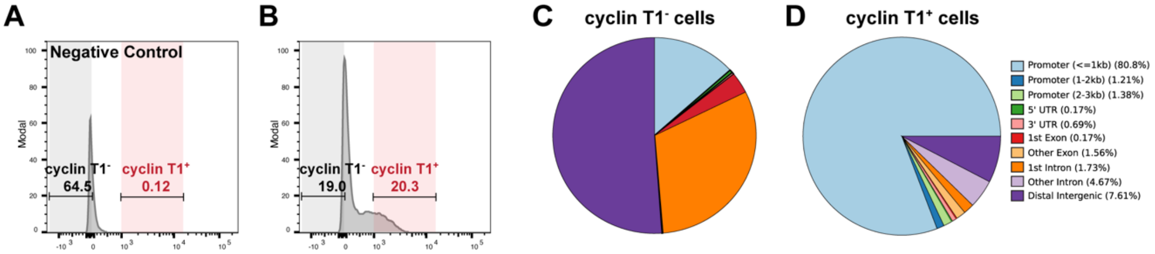


**Figure S3. Populations isolated for CaTS-ATAC-seq and the distribution of open chromatin regions across the genome in cyclin T1$^+$ and cyclin T1$^-$ cells.**

**(A, B)** Representative flow cytometry histograms showing the gating strategy used for FACS isolation of cyclin T1$^-$ and cyclin T1$^+$ primary NEPs for CaTS-ATAC analysis. Following gating based on the negative control (A), on average, the bottom 20% (grey, cyclin T1$^-$ cells) and top 20% (red, cyclin T1$^+$ cells) of the cells were sorted according to cyclin T1 expression (B) and collected for CATS-ATAC-seq. **(C-D)** Pie chart of the genomic distribution of the observed peaks in cyclin T1$^+$ (C) and cyclin T1$^-$ (D) primary NEPs.

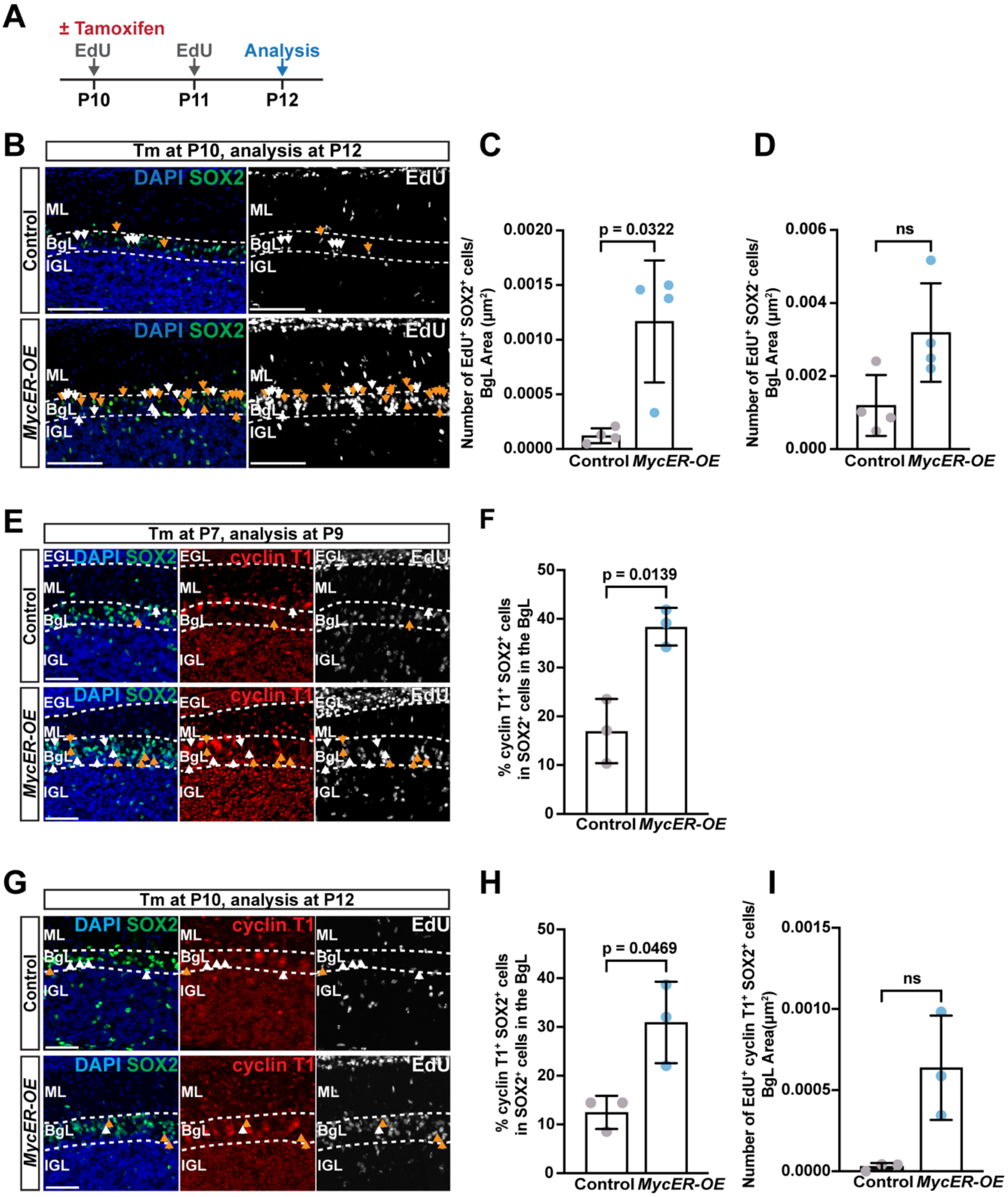


**Figure S4. *Myc* overexpression induces NEP/Bg proliferation in a cyclin T1-dependent manner.**

**(A)** Experimental paradigm for inducing *Myc* overexpression in controls and *MycER-OE* mice at P10 with analysis 2 days later at P12. **(B)** Immunofluorescent analysis of EdU$^+$ and SOX2$^+$ cells in the BgL of control and *MycER-OE* mice at P12. Orange arrows indicate EdU$^+$ SOX2$^+$ cells; white arrows indicate EdU$^+$ SOX2$^-$ cells. **(C)** Quantification of the density of EdU$^+$ SOX2$^+$ cells in the BgL reveals an increase in Bg proliferation in *MycER-OE* mice compared to controls at P12 (Welch’s t-test, $p=0.0322$, $n=4$). **(D)** Quantification of the density of $EdU^{+}$ $SOX2^{-}$ cells in the BgL shows no statistical significance between *MycER-OE* mice and control mice at P12 (Welch’s t-test, $p=0.0532$, $n=4$). **(E)** Immunofluorescent analysis of $EdU^{+}$, cyclin $T1^{+}$ and $SOX2^{+}$ cells in the BgL of control and *MycER-OE* mice at P9. Orange arrows indicate $EdU^{+}$ $SOX2^{+}$ cyclin $T1^{+}$ cells; white arrows indicate $EdU^{-}$ $SOX2^{+}$ cyclin $T1^{+}$ cells. **(F)** Quantification of the percentage of $SOX2^{+}$ cyclin $T1^{+}$ cells in all $SOX2^{+}$ cells in the BgL shows a significant increase in the *MycER-OE* mice compared to controls (Welch’s t-test, $p=0.0139$, $n=3$). **(G)** Immunofluorescent analysis of $EdU^{+}$, cyclin $T1^{+}$ and $SOX2^{+}$ cells in the BgL of control and *MycER-OE* mice at P12. Orange arrows indicate $EdU^{+}$ $SOX2^{+}$ cyclin $T1^{+}$ cells; white arrows indicate $EdU^{-}$ $SOX2^{+}$ cyclin $T1^{+}$ cells. **(H)** Analysis of the percentage of cyclin $T1^{+}$ $SOX2^{+}$ cells in the BgL shows an increase in the proportion of cyclin $T1^{+}$ Bg in *MycER-OE* animals compared with controls at P12 (Welch’s t-test, $p=0.0469$, $n=3$). **(I)** Quantification of the density of $EdU^{+}$ cyclin $T1^{+}$ $SOX2^{+}$ cells in the BgL shows no changes between *MycER-OE* and control mice at P12 (Welch’s t-test, $p=0.0805$, $n=3$). mean±SD. Scale bars: 50 µm. ML: molecular layer, BgL: Bergmann glia layer, IGL: internal granule layer.

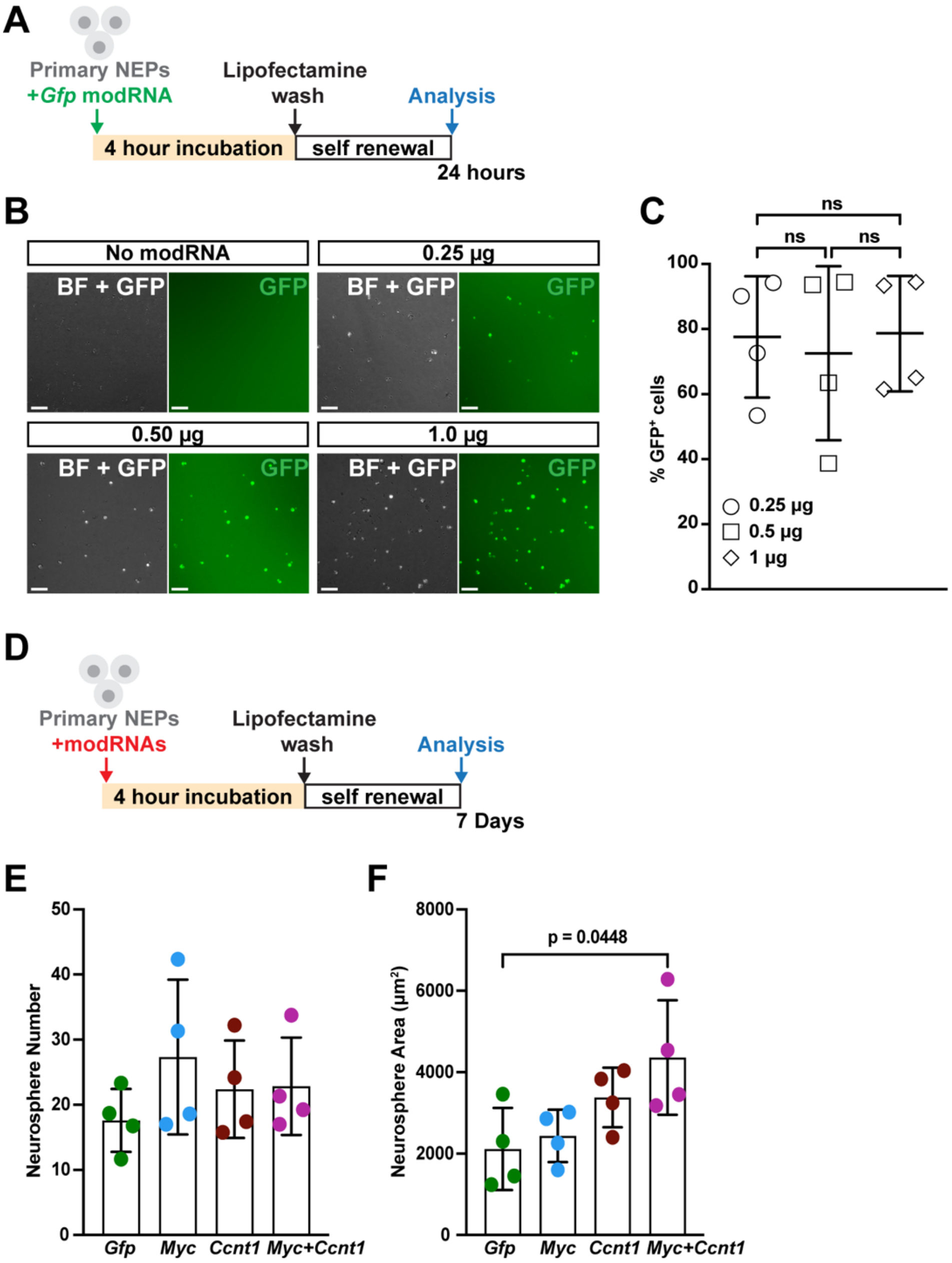


**Figure S5. modRNAs efficiently transfect primary NEPs, and *Myc+Ccnt1* modRNA promotes NEP proliferation but not self-renewal *in vitro*.**

**(A)** Experimental paradigm to assess modRNA transfection efficiency in primary NEP neurosphere cultures established from P1 mouse cerebella. **(B)** Live fluorescence imaging analysis of primary NEPs transfected with *Gfp* modRNA 24 hours post-transfection at different modRNA doses shows successful transfection of the modRNA *in vitro*. **(C)** Analysis of the percentage of live $GFP^+$ cells via flow cytometry shows that, on average, 75% of the cells were efficiently transfected (One-way ANOVA, $F_{(2,9)}=0.0907$, $p=0.9141$, $n=4$). **(D)** Experimental paradigm for the limiting dilution assay. Neurosphere number indirectly measures NEP self-renewal, while neurosphere size indirectly measures NEP proliferation. **(E)** Quantification of the number of spheres following a limiting dilution assay that is analyzed 7 days after modRNA transfection reveals no changes in NEP self-renewal ability following transient *Myc* and/or *Ccnt1* overexpression via modRNAs (One-way ANOVA, $F_{(3,12)}=0.9109$, $p=0.4647$, $n=4$). **(F)** Analysis of the neurosphere area reveals that *Myc+Ccnt1* modRNA treatment promotes an increase in sphere size, reflecting NEP proliferation compared to the *Gfp* control (One-way ANOVA, $F_{(3,12)}=4.165$, $p=0.0308$, $n=4$). Multiple comparisons are shown in the figure. mean±SD. Scale bars: 50 µm.

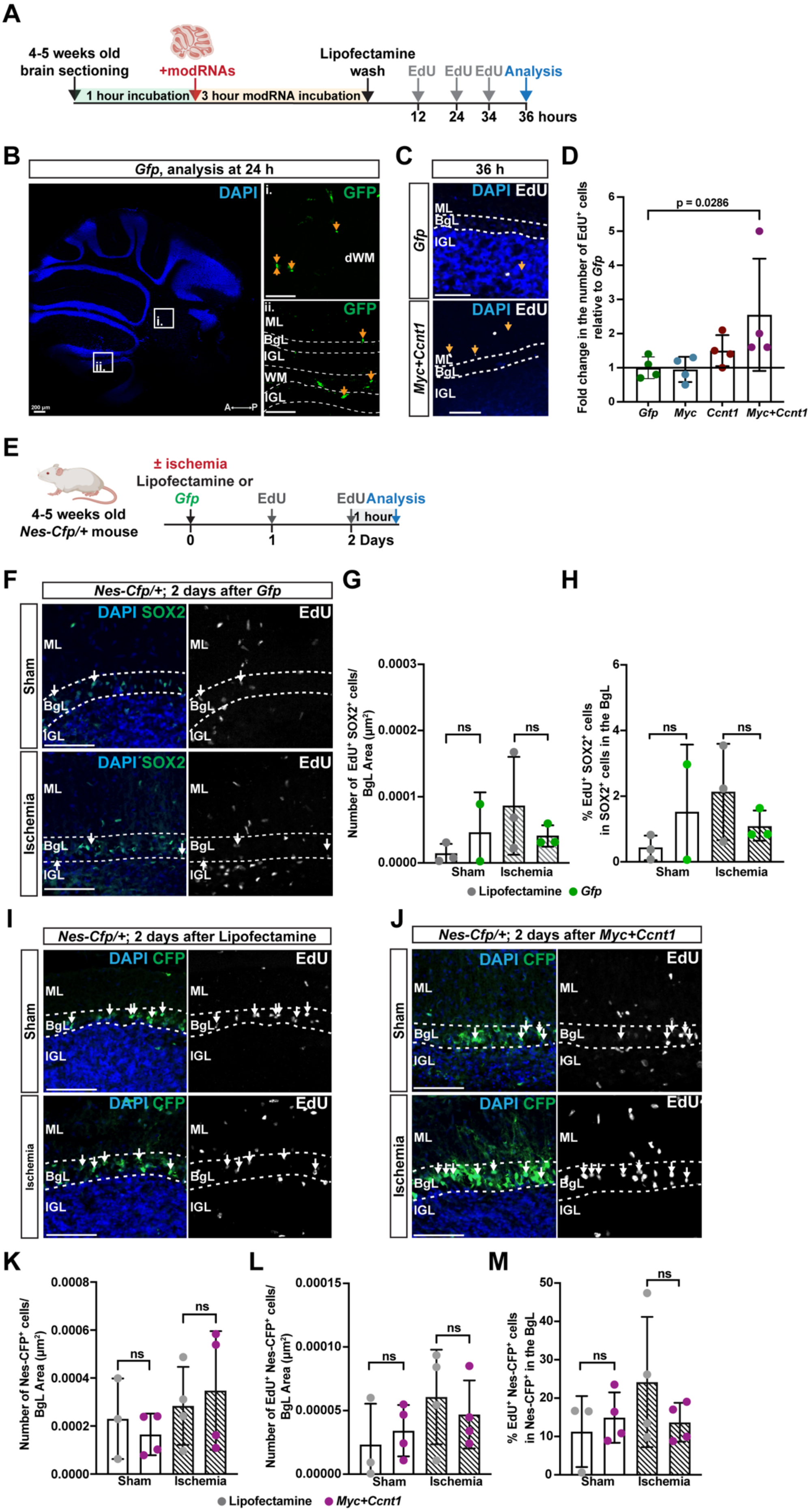

A
4-5 weeks old brain sectioning
+modRNAs
Lipofectamine wash
EdU
EdU
EdU
Analysis
1 hour incubation
3 hour modRNA incubation
12
24
34
36 hours
B
*Gfp*, analysis at 24 h
DAPI
i.
ii.
200 µm
A⟷P
i.
GFP
dWM
ii.
GFP
ML
BgL
IGL
WM
IGL
C
36 h
*Gfp*
DAPI EdU
ML
BgL
IGL
*Myc+Ccnt1*
DAPI EdU
ML
BgL
IGL
D
Fold change in the number of $EdU^+$ cells relative to *Gfp*
0
1
2
3
4
5
6
p = 0.0286
*Gfp*
*Myc*
*Ccnt1*
*Myc+Ccnt1*
E
4-5 weeks old *Nes-Cfp/+* mouse
± ischemia
Lipofectamine or *Gfp*
EdU
EdU
Analysis
1 hour
0
1
2 Days
F
*Nes-Cfp/+*; 2 days after *Gfp*
Sham
DAPI SOX2
EdU
ML
BgL
IGL
ML
BgL
IGL
Ischemia
DAPI SOX2
EdU
ML
BgL
IGL
ML
BgL
IGL
G
Number of $EdU^+$ $SOX2^+$ cells/ BgL Area ($µm^2$)
0.0000
0.0001
0.0002
0.0003
ns
ns
Sham
Ischemia
H
% $EdU^+$ $SOX2^+$ cells in $SOX2^+$ cells in the BgL
0
2
4
6
ns
ns
Sham
Ischemia
Lipofectamine
*Gfp*
I
*Nes-Cfp/+*; 2 days after Lipofectamine
Sham
DAPI CFP
EdU
ML
BgL
IGL
ML
BgL
IGL
Ischemia
DAPI CFP
EdU
ML
BgL
IGL
ML
BgL
IGL
J
*Nes-Cfp/+*; 2 days after *Myc+Ccnt1*
Sham
DAPI CFP
EdU
ML
BgL
IGL
ML
BgL
IGL
Ischemia
DAPI CFP
EdU
ML
BgL
IGL
ML
BgL
IGL
K
Number of Nes-$CFP^+$ cells/ BgL Area ($µm^2$)
0.0000
0.0002
0.0004
0.0006
0.0008
ns
ns
Sham
Ischemia
L
Number of $EdU^+$ Nes-$CFP^+$ cells/ BgL Area ($µm^2$)
0.00000
0.00005
0.00010
0.00015
ns
ns
Sham
Ischemia
M
% $EdU^+$ Nes-$CFP^+$ cells in Nes-$CFP^+$ in the BgL
0
10
20
30
40
50
ns
ns
Sham
Ischemia
Lipofectamine
*Myc+Ccnt1*

**Figure S6. *Myc+Ccnt1* modRNA induces proliferation in the adult cerebellum *ex vivo*, and the density and proliferation of *Nes*$^+$ Bg are not changed by *Myc+Ccnt1* modRNA.**

**(A)** Experimental paradigm for *ex vivo* slice cultures established from P30 cerebella. **(B)** Immunofluorescence analysis of adult cerebellar slices fixed 24 hours after *Gfp* modRNA treatment shows modRNA transfection *ex vivo,* marked by GFP expression **(C)** Immunofluorescent analysis of $EdU^+$ cells 36 hours after *Gfp* modRNA or *Myc+Ccnt1* modRNA treatment of *ex vivo* adult cerebellar sections. **(D)** Quantification of $EdU^+$ cells in adult cerebellar slices cultured *ex vivo* reveals a significant increase in the number of $EdU^+$ cells 36 hours after *Myc+Ccnt1* modRNA treatment compared with the *Gfp* modRNA control (Mann–Whitney U test; $p=0.0286$, $n=4$ sections). **(E)** Experimental paradigm for *in vivo Gfp* modRNA and Lipofectamine injections. **(F)** Immunofluorescent analysis of EdU and SOX2 in the BgL of *Gfp* modRNA-injected cerebella, 2 days after injury in sham and ischemic animals. White arrows indicate proliferating Bg ($EdU^+$ $SOX2^+$). **(G)** Quantification of the density of $EdU^+$ $SOX2^+$ cells in the BgL shows no significant changes between the Lipofectamine-injected and *Gfp* modRNA-injected cerebella in sham and injury conditions (Welch’s t-test; Sham: $p=0.4774$; Ischemia: $p=0.3984$; $n=3$ per group). **(H)** Analysis of the percentage of $EDU^+$ $SOX2^+$ cells within the $SOX2^+$ cells in the BgL shows that the proportion of proliferating Bg is not statistically significantly different between Lipofectamine-injected and *Gfp* modRNA-injected cerebellum in both sham and ischemic animals (Welch’s t-test; sham: $p=0.4405$; ischemia: $p=0.3505$; $n=3$ per group). **(I, J)** Immunofluorescent analysis of $EdU^+$ and Nes-$CFP^+$ cells in the BgL of Lipofectamine-injected (I) and *Myc+Ccnt1* modRNA-injected (J) cerebellum, 2 days after injury. EdU was administered 24 hours after surgery and again 1 hour before brain collection. White arrows indicate proliferating Nes-$CFP^+$ ($EdU^+$ Nes-$CFP^+$). **(K)** Quantification of the density of Nes-$CFP^+$ cells in the BgL shows no significant changes between the Lipofectamine- and *Myc+Ccnt1* modRNA-injected cerebella in both sham and ischemic animals (Welch’s t-test; Sham: $p=0.5845$, Ischemia: $p=0.6293$; Lipofectamine $n=3$/condition, *Myc+Ccnt1* modRNA $n=4$/condition). **(L)** Quantification of the density of Nes-$CFP^+$ $EdU^+$ cells in the BgL reveals no significant differences between the Lipofectamine- and *Myc+Ccnt1* modRNA-injected cerebella in both sham or ischemic animals (Welch’s t-test; Sham: $p=0.6379$, Ischemia: $p=0.3128$, Lipofectamine $n=3$/condition, *Myc+Ccnt1* modRNA $n=4$/condition). **(M)** Quantification of the percentage of $EdU^+$ cells in the Nes-$CFP^+$ cells in the BgL reveals no significant changes in the proportion of proliferating Nes-$CFP^+$ cells following *Myc+Ccnt1* modRNA treatment compared with Lipofectamine in both sham and ischemic animals (Welch’s t-test; Sham: $p=0.5964$, Ischemia: $p=0.2346$, Lipofectamine $n=3$/condition, *Myc+Ccnt1* modRNA $n=4$/condition). mean±SD. Scale bars: B: 200 μm; i, ii: 50 μm; C, F, I, J: 50 μm. ML: molecular layer, BgL: Bergmann glia layer, IGL: internal granule layer.

### List of Tables

**Supplementary Table 1.** Differentially open chromatin between cyclin $T1^{+}$ and cyclin $T1^{-}$ primary NEPs ($|log2fc|>0.5$, $FDR<0.1$).

**Supplementary Table 2.** Gene Ontology (GO) analysis of biological processes in differentially opened chromatin regions ($|log2fc|>0.5$, $FDR<0.1$) in cyclin $T1^{+}$ primary NEPs.

**Supplementary Table 3.** Sequence information for each modRNA construct and the primer sequences used for synthesis.

**Supplementary Table 4.** List of antibodies used in the study.

**Supplementary Table 5.** Summary table of the statistical analyses.

**Supplementary Table 4.** List of antibodies used in the study.

| Target | Catalog Number | Company | Dilution |
| --- | --- | --- | --- |
| Goat anti-SOX2 | AF2018 | R&D Systems | 1:1000 (pups)<br>1:200 (adult) |
| Chicken anti-GFAP | ab4674-50ul | Abcam | 1:1000 |
| Chicken anti-GFP (CFP, GFP) | ab13970 | Abcam | 1:1000 |
| Mouse anti-MKI67 | ab279653 | Abcam | 1:1000 |
| Rabbit anti-IBA1 | ab178846-100ul | Abcam | 1:500 |
| Rabbit anti-S100β | ab52642-100ul | Abcam | 1:500 |
| Rabbit anti- cyclin T1 | ab238940-100ug | Abcam | 1:1000 (*in vitro, in vivo)*<br>1:4000 (intracellular) |
| Rabbit anti-MYC | ab32072-100ul | Abcam | 1:500 (*in vivo)*<br>1:1000 (*in vitro)* |
| Mouse anti-CD31 | 550274 | BD Bioscience | 1:100 |
| Mouse anti-NEUN | MAB377 | Millipore | 1:500 |
| Rabbit anti-PH3 | 06-570 | Millipore | 1:1000 |
| **Secondary or conjugated antibodies** | | | |
| MYC (9E10) FITC | 13-2511 | Invitrogen | 1:4000 |
| Rat anti-MKI67 eFluor™ 450 | 48-5698-82 | Invitrogen | 1:1000 |
| Alexa Fluor® 750 Anti-RNA polymerase II CTD repeat YSPTSPS (phospho S2) | ab321486 | Abcam | 1:200 |
| Donkey anti-rabbit Alexa Fluor™ Plus 488 | #32790 | ThermoFisher | 1:500 |
| Donkey anti-mouse Alexa Fluor™ Plus 555 | #32773 | ThermoFisher | 1:500 |
| Donkey anti-goat Alexa Fluor™ Plus 488 | 15930877 | FisherScientific | 1:500 |
| Donkey anti-mouse Alexa Fluor™ Plus 647 | 15927745 | FisherScientific | 1:500 |
| Donkey anti-chicken Alexa Fluor™ Plus 488 | 17777517 | FisherScientific | 1:500 |
| Donkey anti-rabbit Alexa Fluor™ Plus 647 | 16239260 | FisherScientific | 1:500, 1:2000 (intracellular) |

| | | | |
|---|---|---|---|
| Donkey anti-mouse Alexa Fluor™ Plus 488 | #32790 | ThermoFisher | 1:500 |
| Donkey anti-chicken Alexa Fluor™ Plus 647 | A78952 | ThermoFisher | 1:500 |
| Donkey anti-goat Alexa Fluor™ Plus 647 | A32849 | ThermoFisher | 1:500 |
| Donkey anti-rabbit Alexa Fluor™ Plus 555 | A32794 | ThermoFisher | 1:500 |
| Donkey anti-goat Alexa Fluor™ Plus 555 | A21432 | ThermoFisher | 1:500, 1:2000 (intracellular) |
| DAPI | MBD0015-1ML | Sigma-Aldrich | 1:1000 |
